# Host cell membrane lysis modulates parasite spindle microtubules during *Plasmodium* microgametogenesis

**DOI:** 10.64898/2026.12.15.774164

**Authors:** Yvonne Sokolowski-Adams, Buyuan He, Lilian P Dorner, Djamila Aschrafi, Sandra Bennink, Antonia Böhmert, Philipp Ehmann, Sina Heineken, Philip Kirschner, Niclas Maier, Leander Sauerbrey, Marek Cyrklaff, Charlotta Funaya, Gabriele Pradel, Franziska Hentzschel, Friedrich Frischknecht

## Abstract

Egress of malaria parasites from infected host cells requires lysis of the vacuolar and host cell membranes using distinct mechanisms at different life cycle stages. Here we use multi-modal imaging of wildtype and mtrap(-) parasites incapable of lysing the host cell to investigate the last steps of male gametogenesis, where nuclear fission is linked to axoneme beating and parasite egress. We show that the initiation of axonemal movement is independent of membrane lysis and causes the rupture of the unique bipartite microtubule organizing center that nucleates simultaneously intranuclear spindles and cytosolic axonemes. In contrast, spindle microtubule retraction, DNA condensation, and nuclear fission depend on host cell lysis. Artificial membrane disruption partially restores these processes in mtrap(-) parasites and permits gamete formation. Together, our findings reveal that axoneme-driven mechanical forces and membrane-dependent signaling act as distinct but coordinated inputs to ensure the formation of nucleated, motile gametes and malaria transmission.

## Introduction

Malaria parasites have a complex life cycle featuring multiple replicative stages and motile forms, of which only male gametes are flagellated. *Plasmodium* gametes form from gametocyte precursor cells in the mosquito midgut immediately after the insect takes its blood meal. Activated by the change in temperature, pH, and chemical environment, the male gametocyte undergoes three rounds of closed mitosis, during which the genome is replicated without nuclear division^1–3^. Concomitantly with genome replication, eight axonemes are assembled, ultimately giving rise to eight male (micro-) gametes ^4–6^. Upon release from the host cell, these microgametes swim in the mosquito midgut to search for and fertilize a female (macro-) gamete. In most studied organisms, flagella beat in a chiral manner and form from axonemal microtubules (MT) that extend outwards from a basal body that is located beneath the plasma membrane^7^. In contrast, the flagella of malaria parasites beat with an ambidextrous pattern^8^ and are generated in a non-canonical way^9,10^. *Plasmodium* axonemes are formed within the cytoplasm of activated male gametocytes from basal bodies, which are anchored at the nuclear envelope. Furthermore, these basal bodies are connected across a nuclear pore to spindle pole body like microtubule organizing centers (MTOCs; called centriolar plaques in *Plasmodium*) that, concomitantly with axoneme assembly in the cytoplasm, polymerize spindle MT within the nucleus (Fig. 1A). How axoneme assembly is mechanistically coupled to spindle assembly and gives rise to gametes is not well understood ^11–13^.

**Figure 1:**
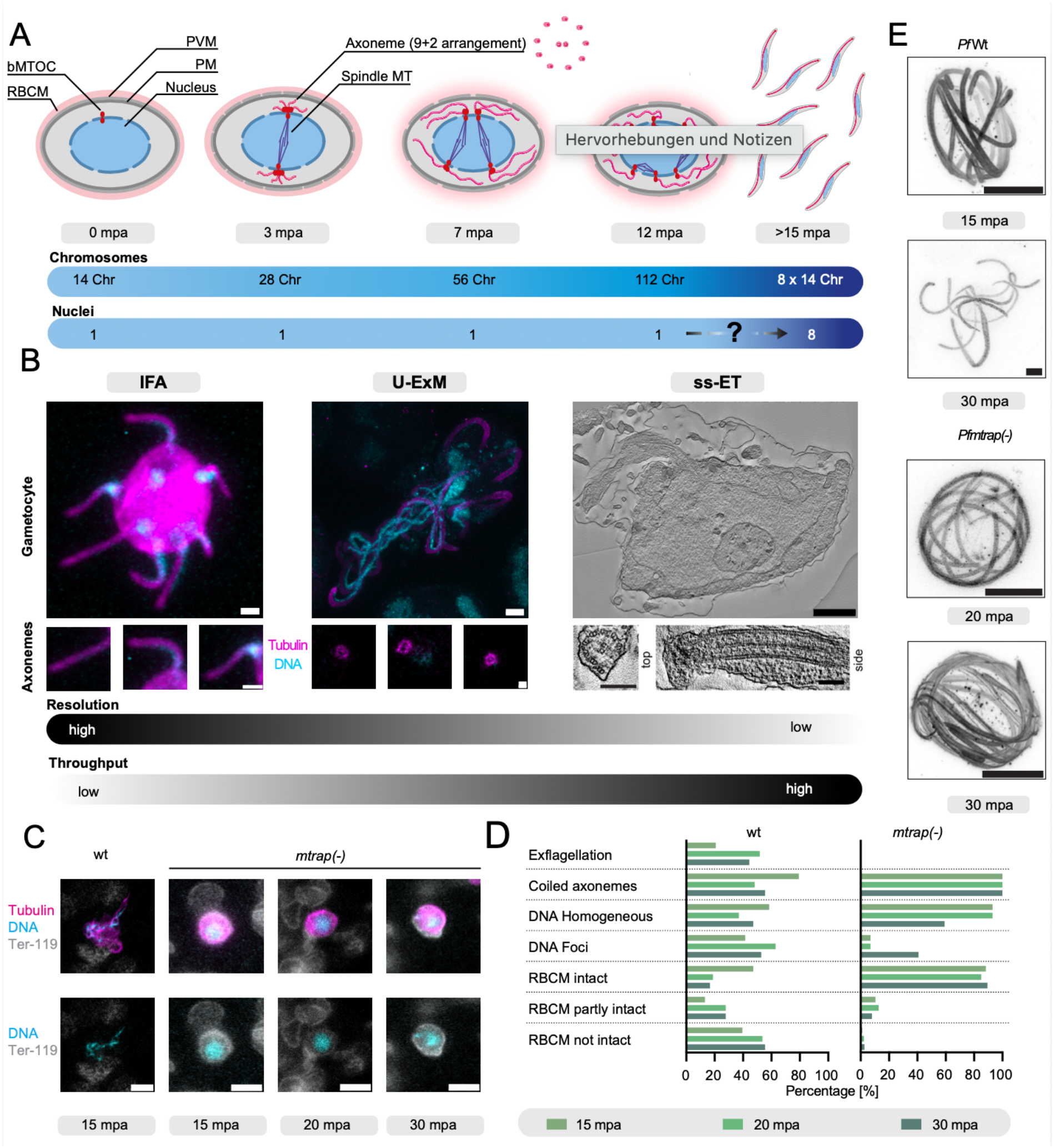
3D microscopy techniques and male gametogenesis. A. Schematic overview of male gametogenesis following activation of male gametocytes. Gametocytes are enclosed by three membranes: the parasite plasma membrane (PM), the parasitophorous vacuole membrane (PVM), and the red blood cell membrane (RBCM). Following activation, spindle microtubule (MT) formation and axoneme assembly are coordinated through a bipartite microtubule-organizing center (bMTOC) that spans the nuclear envelope. In parallel, three rounds of DNA replication and endomitosis occur alongside axoneme formation and the rupture of the PVM and RBCM. Nuclear division takes place as the flagellated gametes emerge. Major structures and cellular events are indicated. B. Complementary imaging approaches used to visualize axoneme formation. Maximum-intensity projections of a z-stack of a wild-type (WT) male gametocyte at 15 min post-activation (mpa) imaged by an immunofluorescence assay (IFA) (Scale bar: 1 µm) or by ultrastructure expansion microscopy (U-ExM) (Scale bar: 5 µm (overview) and 1 µm (magnified view)). Tubulin is shown in magenta and DNA in cyan. Expansion factor for U-ExM: 4.3 x. All magnified views show single optical sections. Serial-section electron tomography (ss-ET) shows a wt male gametocyte at 20 mpa. The overview illustrates the ultrastructural organization of axonemes and nucleus, with the magnified view showing the organization of individual MTs and their associated structures. The tomographic reconstruction comprises 10 overlapping stacks projected in z. Scale bar: 1 µm (overview); 200 nm (magnified view). C. Representative widefield immunofluorescence images of activated WT and *mtrap(-)* gametocytes fixed at the indicated time points post-activation (mpa). The merged images show tubulin (magenta), DNA (cyan), and the red blood cell membrane marker Ter-119 (grey). A second row showing only DNA and Ter-119 highlights the integrity of the red blood cell membrane (RBCM). WT gametocytes undergo exflagellation, whereas *mtrap(-)* gametocytes remain trapped within the RBC. Images were acquired using a Zeiss CD7 widefield microscope. Scale bar: 5 µm. D. Quantification of gametocyte morphology, DNA distribution and RBCM integrity following activation. Gametocytes were classified according to axoneme morphology (exflagellating or coiled), DNA distribution (homogeneous or focal), and RBCM integrity (intact or disrupted) at 15, 20, and 30 mpa. WT and *mtrap(-)* gametocytes were analyzed across two independent biological replicates (WT, n = 149 cells; *mtrap(-)*, n = 249 cells). Data are presented as proportions of analyzed gametocytes. E. Representative U-ExM images of *P. falciparum* WT and *mtrap(-)* gametocytes fixed at the indicated time points post-activation. Maximum-intensity projections of z-stacks show tubulin in greyscale. Scale bars: 5 µm.

Following activation of male gametocytes in the mosquito midgut, the initial bipartite microtubule organizing center (bMTOC) duplicates and forms a mitotic spindle, followed by two more rounds of duplication alongside spindle formation and DNA replication^12,14^. At the same time as the chromosomes are replicated and likely separated by the retracting spindle MT, axonemes elongate in the cytoplasm. Simultaneously, cytoplasmic vesicles fuse with the plasma membrane of the intracellular parasite and secrete their contents, leading to the rupture of the parasite’s surrounding parasitophorous vacuolar membrane (PVM) and the red blood cell membrane (RBCM)^15^ (Figure 1A). Deletion of proteins involved in vesicle secretion or enzymes that play a role in membrane rupture leads to trapping of the moving axonemes within the parasite and failed gamete egress^16–19^. It is, however, not clear how far gametogenesis proceeds in these ‘egress-impaired’ parasite lines and how microgametes are assembled. To disentangle these last steps of gametogenesis and egress, we employed high-resolution 3D imaging (Fig. 1B) on wild-type (wt) and egress-impaired parasite lines lacking the merozoite thrombospondin-related anonymous protein (MTRAP) in combination with pharmacological interventions^19,20^. We find that axonemes form by zipping of doublet MT, that axonemal motility pulls part of the nucleus into the budding gametes and ruptures the bipartite MTOC, and that spindle microtubule retraction and nuclear fission depend on membrane lysis. Our results suggest that membrane lysis is essential to break the physical barrier that otherwise keeps the axonemes within the cell, as well as for outside-in signaling to trigger spindle MT retraction and genome separation into budding gametes.

## Results

### Nuclei do not divide in *mtrap(-)* male gametocytes

Understanding complex 3D phenomena at high resolution within dynamic cells requires either super-resolution live-cell microscopy or fixed samples from different time points, followed by time-consuming 3D electron microscopy with ultrastructure expansion microscopy (U-ExM) (Figure 1B). To study the role of MT in gametogenesis, we opted to employ a mix of U-ExM and 3D electron tomography, as both techniques allow reliable detection of spindle MT and axonemes^9,12,21^. Throughout our work, we investigated the rodent-infecting model malaria parasite *P. berghei* wt strain ANKA^22^ and *mtrap(-)* gametocytes^19^ at various time points between 10 and 40 minutes post-activation (mpa). Additionally, human-infecting *P. falciparum* strain NF54^23^ and a *mtrap(-)* mutant^20^ were analyzed before activation and at 15 and 30 mpa. At 15 mpa, most wt parasites of both species showed fully formed flagella, while most *mtrap(-)* parasites showed intracellular axonemes but no egressed gametes (Figure 1C-E). Even at extended times post-activation (30 and 40 mpa), we only detected intracellular axonemes for *mtrap(-)* parasites, while the RBC membrane stayed intact in over 80% of cases at each investigated time point (Figure 1C-E). To investigate potential differences in the parasite nucleus, we first stained DNA with Hoechst, revealing that around 50% of wt parasites showed clearly separated DNA foci at 15, 20, and 30 mpa, while over 80% of *mtrap(-)* parasites showed a homogeneous DNA signal at 15 and 20 mpa (Figure 1C,D). Only at 30 mpa did *mtrap(-)* parasites show a similar pattern of DNA staining as the wt (Figure 1D). To investigate this difference in more detail, we first used U-ExM on *mtrap(-)* parasites. The pan-protein stain NHS ester, in addition to Hoechst staining, suggested a large intact nucleus without any nuclear protrusion sites in 54 out of 56 expanded *mtrap(-)* gametocytes across different time points, although the integrity of the nucleus could not be reliably assessed by fluorescence microscopy alone (Figure 2A). In the *P. falciparum mtrap(-)* mutants, the DNA signal likewise remained predominantly homogeneous, and no separated microgametes could be detected, while the *P. falciparum* wt readily exflagellated (Figure 1E). For a more detailed view, we next investigated *P. berghei* gametocytes by serial section electron tomography (ss-ET)^24^. To this end, we chemically fixed gametocytes of both *P. berghei* wt and *mtrap(-)* parasites at different times post-activation, generated serial semithin (200 nm) sections, and produced tomograms from these (Table 1). Following assembly of the individual tomograms (7 to 120 per cell) into 3D volumes, subcellular structures of interest were rendered, and 3D models were generated (Figure 2B, Supplementary Figure 1, Supplementary Videos 1-4). These models covered approximately a quarter to the entire volume of the total cell and revealed subcellular structures such as hemozoin crystals, nuclear pores, and MTOCs, as well as three different sets of MT: the spindle, axonemal, and basket MT (Figure 2B, Table 1, Supplementary Figure 1). Importantly, in *mtrap(-)* parasites, we found unruptured PVM and RBCM as well as a single intact nucleus, providing direct ultrastructural evidence that the nuclei remain undivided and confirming and extending the light microscopy data. In some examples, we found axonemes in the *mtrap(-)* mutant trying to push the plasma membrane and the surrounding membranes, which, however, remained intact (Supplementary Figure 2A,B). In these cells, the nucleus could become strongly deformed and appeared to protrude toward the site of attempted egress, while remaining a single continuous nuclear entity. These cells were likely fixed while unsuccessfully attempting to exflagellate, with motile axonemes that were, however, not able to break through the still intact outer membranes (Supplementary Figure 2A,B). A similar distorted nuclear morphology was only rarely observed by expansion microscopy. More frequently, *mtrap(-)* parasites displayed a large, spherical nucleus without visible nuclear protrusions or evidence of nuclear separation (Supplementary Figure 2B). Taken together, these observations suggest that, although nuclear deformation can occur in *mtrap(-)* parasites, nuclear fission and exflagellation are strongly impaired.

**Figure 2:**
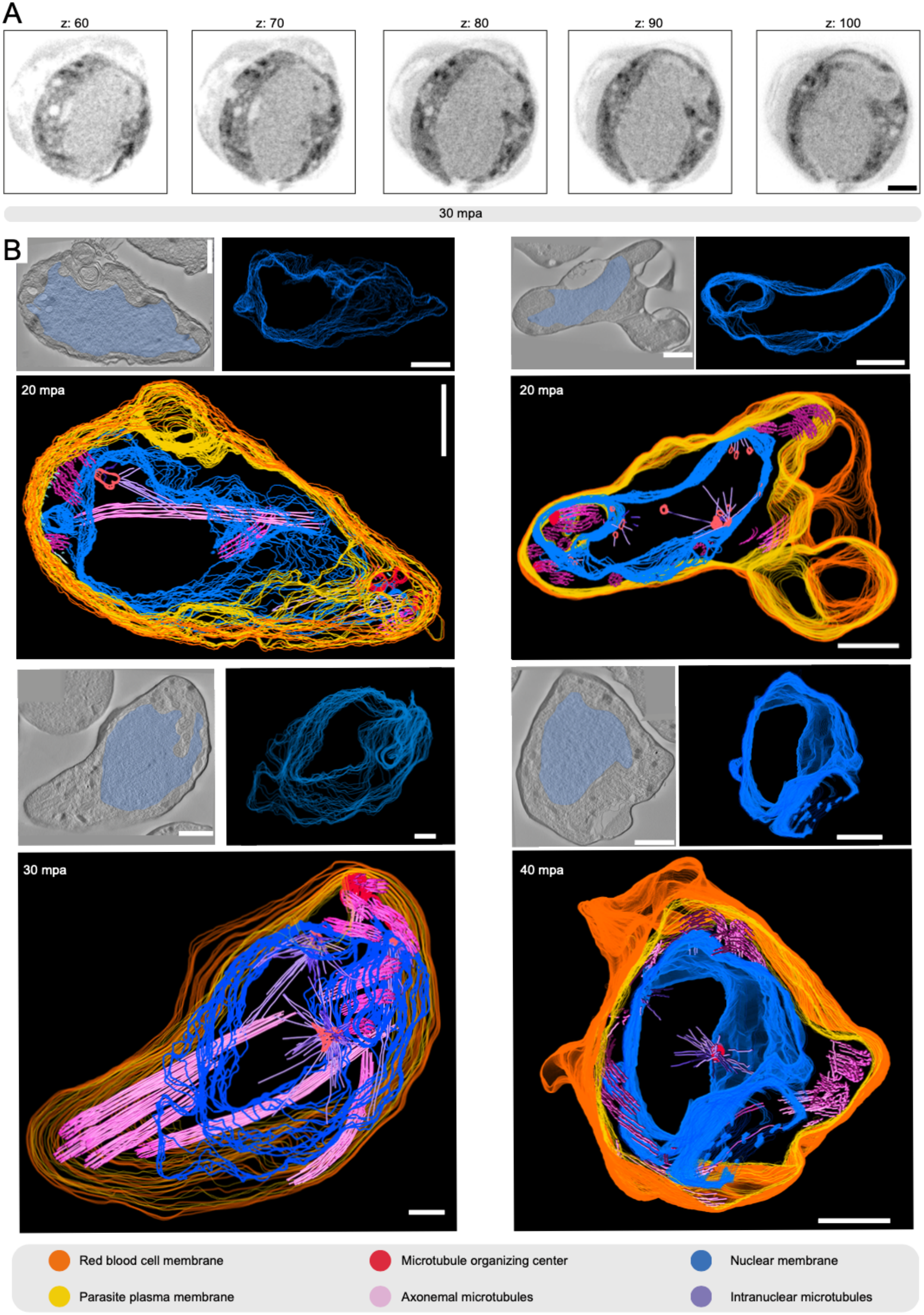
Altered progression of DNA condensation and no nuclear division in *mtrap(-)* gametocytes after activation. A. Representative U-ExM image of a *mtrap(-)* gametocyte showing the predominant phenotype observed across different time points post-activation (20, 30, and 40 mpa). Of 56 expanded gametocytes analyzed, 54 displayed a similar morphology. A single optical section at different z-positions is shown with total protein signal (NHS-ester) stained in grey. Scale bars: 5 µm. B. Serial-section electron tomography (ss-ET) of four *mtrap(-)* gametocytes fixed between 20 and 40 mpa, as indicated. The upper row on the left shows greyscale electron microscopy images of selected tomographic sections with the nucleus colored in cyan. The upper row on the right shows the corresponding surface-rendered three-dimensional reconstructions of the nucleus. The lower image shows the surface rendering of the whole ss-ET. The lowest row indicates the color code used for the different structures in the surface-rendered models, including the plasma membrane (PM), parasitophorous vacuole membrane (PVM), red blood cell membrane (RBCM) and spindle microtubules. Although both the PM and PVM remained intact, they were not separately represented in the surface-rendered models. All three membranes are visible in the higher-magnification images in Supplementary Figure 1. Scale bars: 1 µm.

**Table 1:**
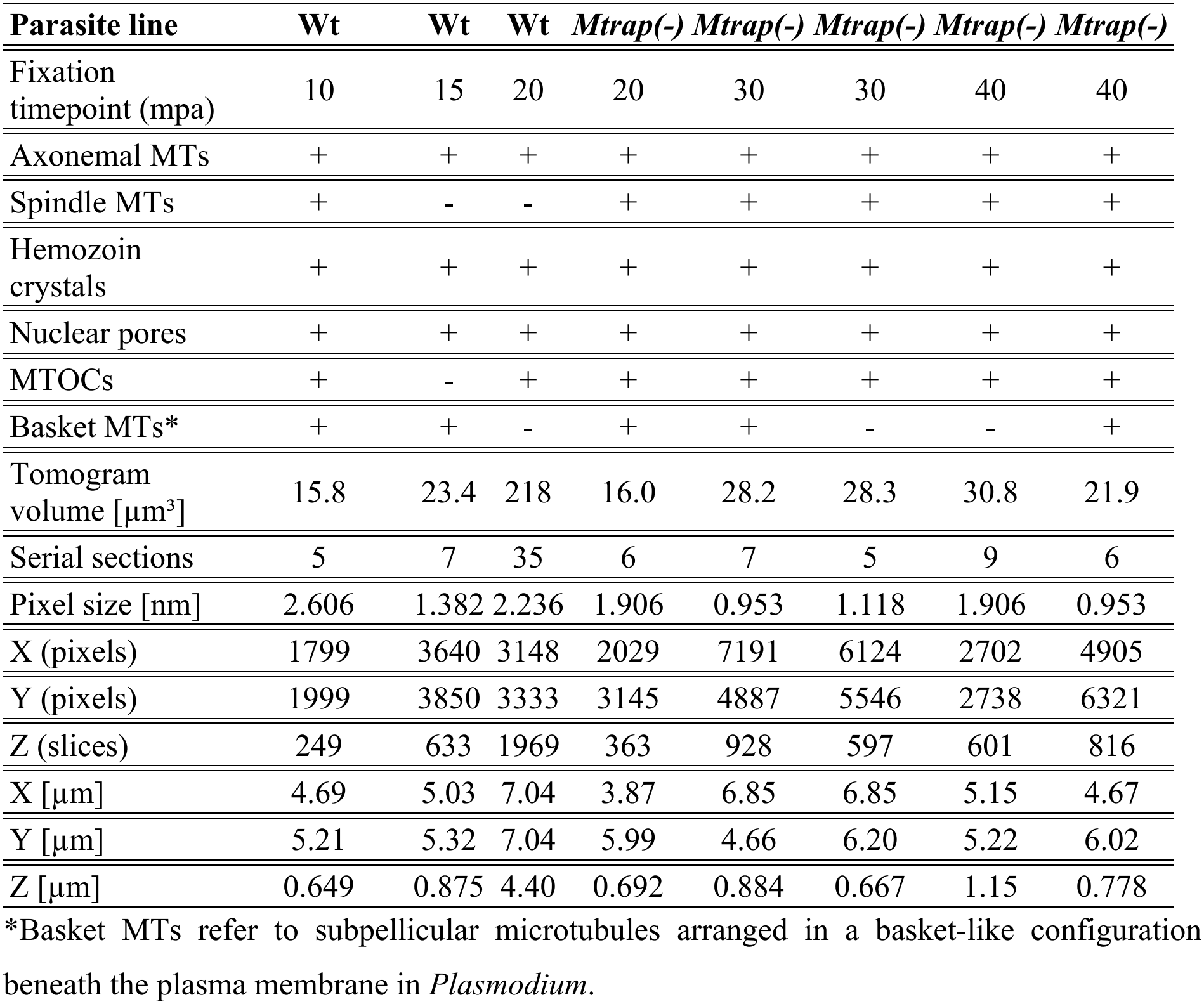
Summary of key findings within the ss-ET data sets.

| **Parasite line** | **Wt** | **Wt** | **Wt** | ***Mtrap(-)*** | ***Mtrap(-)*** | ***Mtrap(-)*** | ***Mtrap(-)*** | ***Mtrap(-)*** |
|---|---|---|---|---|---|---|---|---|
| Fixation timepoint (mpa) | 10 | 15 | 20 | 20 | 30 | 30 | 40 | 40 |
| Axonemal MTs | + | + | + | + | + | + | + | + |
| Spindle MTs | + | - | - | + | + | + | + | + |
| Hemozoin crystals | + | + | + | + | + | + | + | + |
| Nuclear pores | + | + | + | + | + | + | + | + |
| MTOCs | + | - | + | + | + | + | + | + |
| Basket MTs* | + | + | - | + | + | - | - | + |
| Tomogram volume [µm<sup>3</sup>] | 15.8 | 23.4 | 218 | 16.0 | 28.2 | 28.3 | 30.8 | 21.9 |
| Serial sections | 5 | 7 | 35 | 6 | 7 | 5 | 9 | 6 |
| Pixel size [nm] | 2.606 | 1.382 | 2.236 | 1.906 | 0.953 | 1.118 | 1.906 | 0.953 |
| X (pixels) | 1799 | 3640 | 3148 | 2029 | 7191 | 6124 | 2702 | 4905 |
| Y (pixels) | 1999 | 3850 | 3333 | 3145 | 4887 | 5546 | 2738 | 6321 |
| Z (slices) | 249 | 633 | 1969 | 363 | 928 | 597 | 601 | 816 |
| X [µm] | 4.69 | 5.03 | 7.04 | 3.87 | 6.85 | 6.85 | 5.15 | 4.67 |
| Y [µm] | 5.21 | 5.32 | 7.04 | 5.99 | 4.66 | 6.20 | 5.22 | 6.02 |
| Z [µm] | 0.649 | 0.875 | 4.40 | 0.692 | 0.884 | 0.667 | 1.15 | 0.778 |

\*Basket MTs refer to subpellicular microtubules arranged in a basket-like configuration beneath the plasma membrane in *Plasmodium*.

### Axonemes tunnel nuclei, are highly variant and polyglutamylated

Intriguingly, close investigation of the 3D volumes revealed that axonemes in the *mtrap(-)* mutant were not only surrounding the nuclei but could form cytoplasmic tunnels through the nucleus (Supplementary Figure 3A,B). The tunneled nuclear envelope remained intact along the entire tunnel, which could be several micrometers long and as little as 200 nm in diameter (Supplementary Figure 3A,B). Curiously, the nucleus could be tunneled not only by a single axoneme but also by several axonemes and even by just part of an axoneme (Supplementary Figure 3A), suggesting high nuclear deformability. As previously noted, we also observed non-canonical axonemes with different microtubule arrangements: while most axonemes contained a classical 9+2 (9 doublet MTs surrounding 2 central singlet MTs) pattern^13,25^, others contained alternative arrangements, including 6+0, 9+1, 10+2, or 9 doublets with an additional doublet in the central position. In addition, we observed merged axonemal structures, in which multiple axonemal regions appeared interconnected or clustered, including structures with an S-shaped configuration, and we even found a structure that appeared to represent two fused axonemes (Supplementary Figure 3C). Whether these non-canonical axonemes and merged axonemal structures are capable of producing force or constitute malformed or disintegrating axonemes is not clear. Both ss-ET and U-ExM allowed identification of the axonemal doublets and central pair. In addition to the ultrastructural information, U-ExM revealed a distinct polyglutamylation pattern within the axoneme: while the doublet MTs were polyglutamylated, the central pair lacked detectable polyglutamylation, indicating a distinct post-translational modification state, consistent with previous observations^26^ (Supplementary Figure 3D,E).

### Microtubule doublets zip together during cytoplasmic axoneme formation

At 10 mpa the nuclear spindles could be seen ‘pushing’ the nuclear envelope (Figure 3A), as has also been reported from single-section electron micrographs^27^. As recent work using U-ExM^12,28^ suggested, we also found the bMTOCs intact with basal bodies linked to the nuclear MTOC across a nuclear pore in the ss-ET data (Supplementary Figure 4A), and similar protein densities at the nuclear peripheries using expansion microscopy (Supplementary Figure 4B). We found that MT emerging from basal bodies were not yet completely arranged in parallel but splayed apart at some distance from the basal body (Figure 3A,B). This could also be observed in U-ExM analysis of both wt and *mtrap(-)* parasites (Figure 3C). This splaying of doublets away from the basal body could explain the appearance of some of the aberrantly formed axonemes as reported from single sections. When *mtrap(-)* cells were fixed at later time points, the axonemal doublets appeared mostly fully formed (Supplementary Figure 2), suggesting that doublet MT are zipped together during cytoplasmic axoneme assembly. This might happen if the MT growth rate outcompetes the linkage of doublets via dynein motors to each other or via spike proteins to the central pair^29^. Indeed, a recent report showed that the outer dynein arms assemble progressively along the MTs^29^. At the very distal end, the axoneme of *mtrap(-)* parasites fixed at 30 or 40 mpa also appeared splayed and showed, in addition, a typical doublet-to-singlet transition (Supplementary Figure 5), possibly indicating incomplete assembly/growth or the beginning of axoneme breakdown, as previously shown ^26^. In wt at 20 mpa, we observed intact axonemes penetrating the plasma membrane, showing splayed doublets within the cytoplasm at the base of the gamete bud formation (Figure 3D). This indicates that these axonemes might also be zipped together during growth (Figure 3E) and suggests that plasma membrane penetration could help zip or stabilize axonemes during beating.

**Figure 3:**
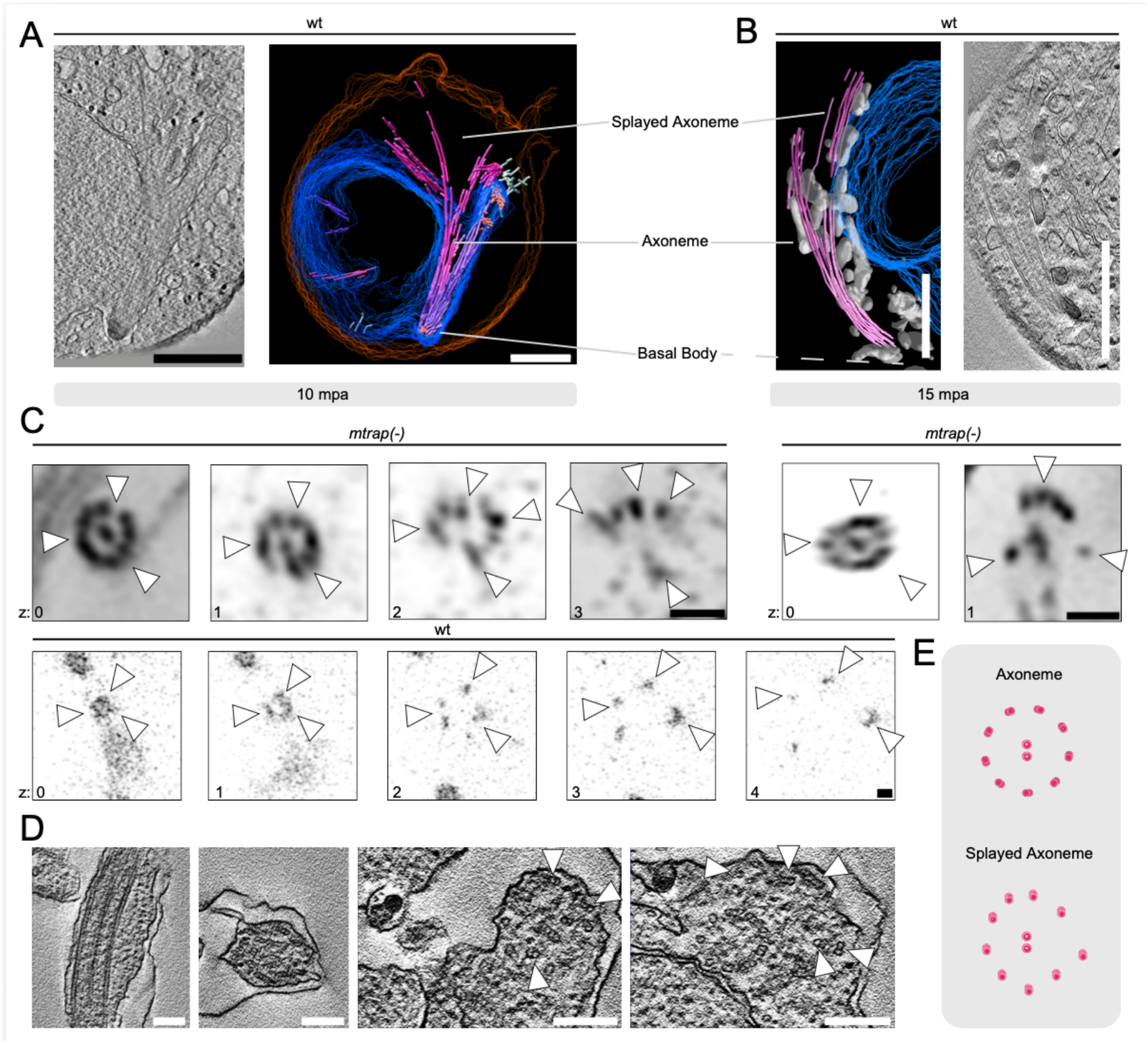
Axonemes form by zipping of microtubule doublets. A. Representative grey-scale electron microscopy image of a wt gametocyte 10 mpa and surface-rendered reconstruction. Microtubule doublets splay at the distal end ((+)-end of the axoneme) of the bipartite microtubule-organizing centre (bMTOC). The axoneme is shown in magenta, the nucleus in blue, the bMTOC in red, and spindle microtubules in violet. Scale bars: 1 µm. B. A second example of an axoneme showing microtubule doublet splaying away from the basal body (bottom). The axoneme is shown in magenta, the nucleus in blue, the bMTOC in red, spindle microtubules in violet, and hemozoin crystals in white. Scale bars: 1 µm. C. Representative U-ExM images of growing axonemes of the *mtrap(-)* and wt parasites. Optical sections are shown from left to right, starting close to the basal body (z: 0) and progressing distally along the axoneme (z > 0). White arrowheads highlight the microtubule doublets within the axonemal structures. Scale bars: 200 nm. D. Representative axoneme showing the progressive splaying of microtubule doublets, from the region close to the basal body (left; longitudinal and frontal views) towards the exflagellation site, where the doublets lose their organized arrangement. White arrowheads highlight the microtubule doublets within the axonemal structures. Scale bars: 200 nm. E. Schematic representation of the canonical 9+2 axoneme arrangement in close proximity to the basal body (top) and a proposed arrangement of microtubule doublets further along the axoneme during its formation.

### Exflagellating gametes pull on the nuclear envelope

In all so far investigated tomograms of activated *mtrap(-)* gametocytes, we observed that the nucleus remained a single entity, raising the question as to when nuclear division takes place. The linkage of the spindle to the axoneme via the bipartite MTOC prompted us to hypothesize that axonemes pull out the genome and nucleus via this linker. To investigate these questions, we first imaged exflagellating wt gametocytes by expansion microscopy. This showed gametes in the process of formation, with axonemes partially protruding or already protruded, and progeny nuclei being pulled out (Figure 4A). We also observed fully formed gametes (Figure 4A). Protruding nuclei were closely associated with the axoneme, similar to previous observations with FIB-SEM^9^. Notably, we could not detect spindle MTs in the gamete nuclei, yet this lack of detection might be due to the strong signal of the nearby axoneme. While a Hoechst-labelled DNA punctum was observed close to the basal body in some protrusion sites, in many cases a clear separation was visible between the tip of the DNA signal and the tip of the tubulin signal. However, given the lack of resolution and the absence of a nuclear envelope marker, it was not possible to detect the nuclear membrane and to distinguish whether the tip of the nucleus with the spindle MTOC remained physically connected to the basal body of the axoneme. Thus, we could not draw conclusions regarding the state of the bMTOC during exflagellation using U-ExM.

**Figure 4:**
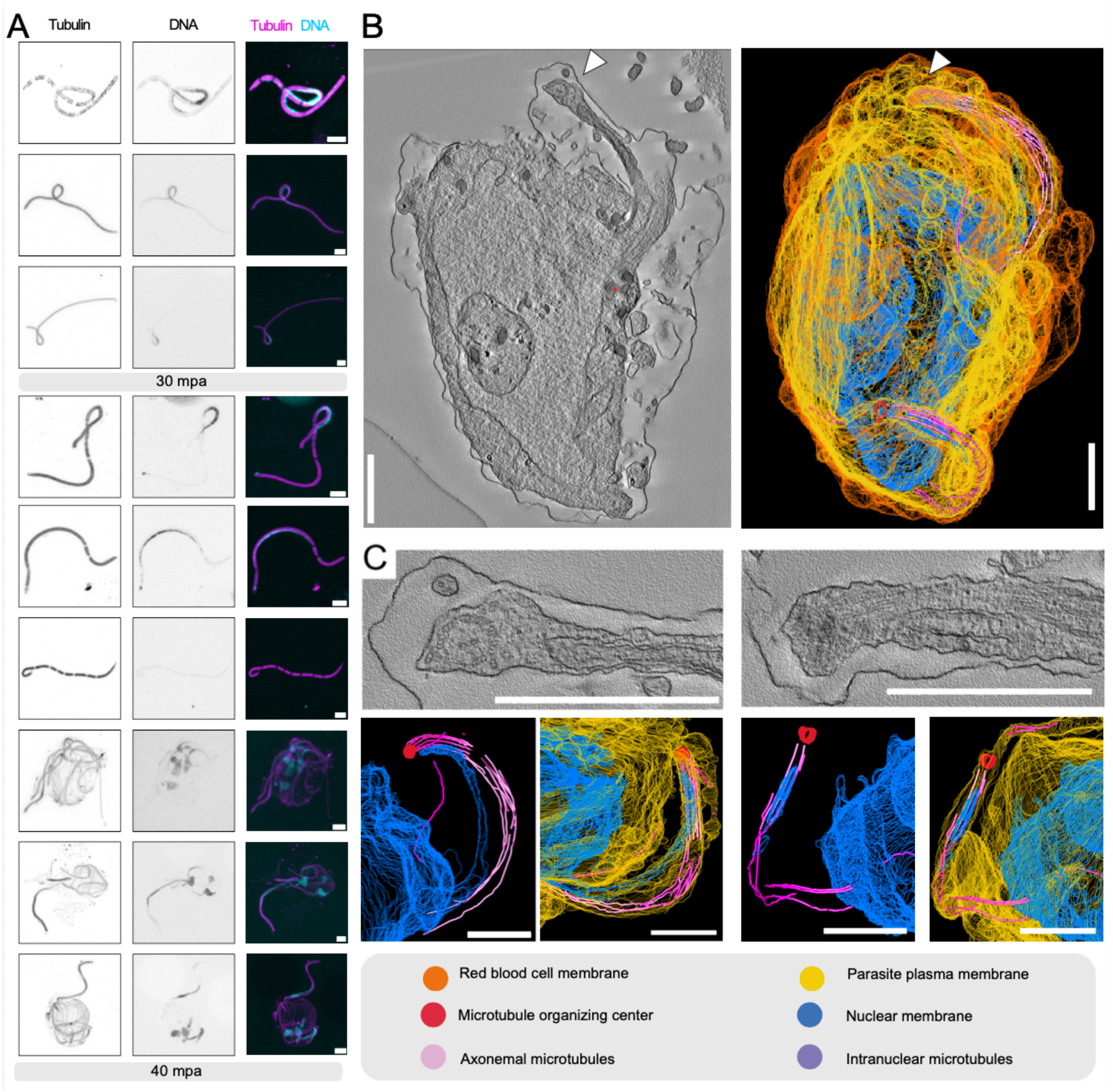
Gamete egress with associated linear nuclear protrusions in wt gametocytes. A. Representative U-ExM images of exflagellating wt gametocytes and free-swimming male gametes at 30 and 40 mpa. Maximum-intensity projections of z-stacks acquired using a 63× oil-immersion objective. Tubulin is shown in magenta and DNA in cyan. DNA signals are not always localized at the tip of the forming or fully formed gamete. Scale bar: 5 µm. B. Overview of a whole-cell serial-section electron tomography (ss-ET) and its corresponding reconstruction of a wt gametocyte at 20 mpa, showing an axoneme (magenta) apparently pushing the plasma membrane (yellow) in proximity to the nuclear envelope (blue). Scale bar: 1 µm. C. Two magnified views of forming gametes from the ss-ET volume shown in (B). The lower shows the surface rendering without and with the parasite membrane. The distance between the axoneme near the basal body and the nuclear envelope can be seen. Under these conditions, no connector was visualized, and nuclear spindle MTs were not detectable.

To overcome these limitations, we fixed wt gametocytes at 20 mpa and prepared the cells for EM to reconstruct an entire cell volume by ss-ET (Figure 4B,C, Supplementary Video 5). Entire volume reconstruction necessitated 120 tomograms over 39 sections and revealed a cell with three emerging microgametes, two of which were associated with a nucleus, a lysed PVM, and a lysed RBCM as indicated by the lack of electron-dense cytoplasm and fragmented membranes (Supplementary Figure 6). The axonemes of the forming microgametes were surrounded by the parasite membrane and also by parts of the PVM and RBCM. The protruding gametes measured approximately 7-8 µm in length, which corresponds to half of a final-formed microgamete (approximately 15 µm, measured in 8 expanded microgametes) ^9,27^. Intriguingly, the main nucleus in the cell body was still largely observed as a single entity. Only one of the exflagellating microgametes carried a fully separate nucleus, while in the other two forming microgametes, the nucleus formed a thin extension from the main nuclear body, indicating that part of the nucleus is pulled out by the microgamete (Fig. 4B,C). In the two budding gametes, the nucleus was tightly associated with the axoneme, which may be indicative of a physical connection supporting uptake. The distance between the tips of the axonemes where the basal body is located^9^ and the tip of the nuclear protrusions was around 200 nm, much longer than the length of the bMTOC, suggesting that the linkage between the two MTOCs is disrupted during gamete emergence (Fig. 4C). Curiously, we found no spindle MT in these nuclear extensions or within the whole nucleus (Figure 4B,C), suggesting that the spindles have retracted or depolymerized.

Taken together, these data support a push-pull hypothesis: nuclear division takes place concomitantly with gamete egress after the link between the nuclear MTOC and basal body was ruptured due to the axonemal push. A close association of the nuclear membrane to the axoneme might help to pull the individual nuclei into the emerging gamete. The data also suggest that spindle MTs shorten in order to pull chromosomes into the nascent progeny nuclei.

### Spindle microtubules shorten and disappear during egress

To further test these hypotheses of spindle MT depolymerization and the separation between the basal body and the nuclear MTOC, we examined the bMTOC in all previously assembled tomograms and generated additional U-ExM volumes of wt and *mtrap(-)*. The first spindle and axonemes start forming a few minutes after activation^30,31^. Axonemes grow progressively yet only start beating prior to egress^12,31^. To investigate the effect of axonemal beating on the bMTOC integrity, we investigated tomograms during the typical progression between 10 and 20 mpa for the wt and for the egress-impaired *mtrap(-)* parasite line between 20 and 40 mpa. In some of the observed bMTOCs, the electron-dense linker between the basal body and the intranuclear MTOC was intact, and in others, it appeared ruptured (Figure 5A). In the ruptured cases, the linker was still attached to the nuclear spindle pole body (Figure 5A). This suggests a scenario where the motile axonemes indeed push the basal body away from the nucleus, exerting a pull on the spindle pole body and probably on the nuclear envelope, which can readily be deformed (Supplementary Figure 3A). At one point, the pull is then high enough for the connection between the two MTOCs to be severed. Axoneme beating and the separation of the bMTOC would then have to be tightly coupled to gamete egress for successful gametogenesis without loss of nuclear material. Premature MTOC separation without egress could lead to a situation as observed for *mtrap(-)* parasites: the axonemes lose their link to the nucleus, and the nucleus is not separated.

**Figure 5:**
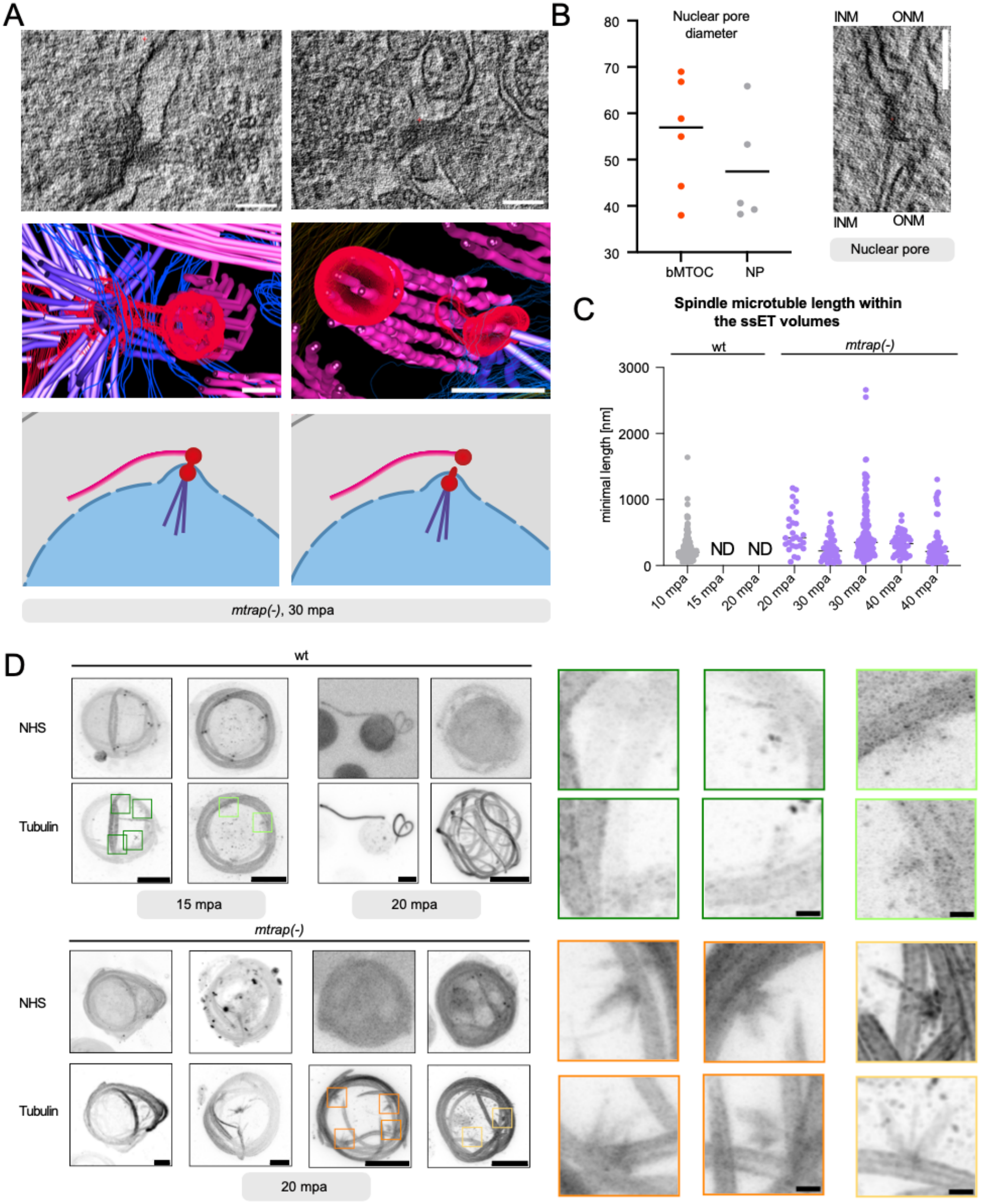
Spindle microtubules retract in WT gametocytes but remain elongated in *mtrap(-)* gametocytes following bMTOC rupture. A. Serial-section electron tomography (ss-ET) tomograms of two different bMTOCs within a *mtrap(-)* gametocyte at 30 mpa, illustrating linker stretching (left) and detachment of the spindle pole body from the basal body (right), together with associated spindle MTs. From top to bottom, projections of the tomograms (greyscale), the corresponding surface-rendered volumes, and schematic models summarizing the observations are shown. The bMTOC is shown in red. Spindle MTs are shown in violet and the nuclear envelope in blue. Scale bar: 200 nm. B. Quantification of nuclear pore diameter in the apparent presence or absence of a connector associated with the bMTOC extending through the pore. Five pores were analyzed for each condition, with multiple measurements taken per example to ensure reliable diameter estimates. The line indicates the mean. A representative transmission electron micrograph of a nuclear pore is shown. Scale bar: 100 nm. C. Measurement of minimal spindle MT length in wt and *mtrap(-)* gametocytes between 10 and 40 mpa. MT lengths were determined in partial ss-ET reconstructions, with the exception of the 20 mpa wt dataset, which stems from an entire gametocyte. ND: not detected. The line indicates the mean. D. Representative U-ExM images of WT (top) and *mtrap(-)* (bottom) gametocytes at 15 and 20 mpa, as indicated. Maximum-intensity projections of z-stacks acquired using a 63× oil-immersion objective are shown. Tubulin and NHS-ester signals are displayed separately in greyscale in the overview images, allowing the bMTOC to be visualized as a protein density. Magnified views of the indicated regions show the individual tubulin signal in greyscale, highlighting the nuclear spindle MTs. Elongated spindle MTs are detectable in *mtrap(-)* gametocytes but are not observed in wt gametocytes under the conditions examined. Of the 59 *mtrap(-)* gametocytes analyzed, 50 displayed elongated, detectable nuclear spindle MTs. Scale bar: 10 µm (overview); 1 µm (magnified views).

As we observed spindle pole bodies with associated spindle MT in tomograms of an *mtrap(-)* parasite at 40 mpa (Figure 2B, Supplementary Figure 2), but not in wt parasites at 20 mpa (Figure 4), we investigated their presence more systematically. We first noted that the nuclear pores associated with the bMTOCs showed a slightly larger diameter than nearby nuclear pores (Figure 5B). Next, we determined the lengths of spindle MT associated with the nuclear MTOC (Figure 5C). This confirmed our initial observations that in wt at 10 mpa there were plenty of long spindle MTs present, while no such MT could be detected at 15 and 20 mpa, after DNA replication was presumably already completed. In contrast, in all examined *mtrap(-)* parasites across all time points, spindle MTs were present at a similar level as at 10 mpa for wt (Figure 5C, Supplementary Figure 2C,D). The EM data also showed spindle MT associated with either intact or ruptured bMTOCs (Figure 2B,5A). These findings suggest that spindle MTs shorten during gametogenesis and that a signal mediating this retraction is missing in *mtrap(-)* parasites.

To increase throughput, we investigated these questions also in U-ExM datasets of activated gametocytes (Figure 5D, Supplementary Figure 2C,D). U-ExM also allowed us to examine the association of spindle MTs with DNA. This revealed three distinct states in the wt 15 mpa. Firstly, cells containing no spindle MTs; secondly, cells containing spindle MTs with associated DNA foci; and thirdly, cells containing spindle MTs with no associated DNA foci. Spindle MTs were observed in 65% of cells (13 out of 20). Among these, 55% (6 out of 11) exhibited spindle MTs without condensed DNA, and 18% (2 out of 11) showed spindle MTs with condensed DNA. Furthermore, 80% (16 out of 20) displayed short spindle MTs during exflagellation. In contrast, after 20 mpa in the *mtrap(-),* over 80% (29 out of 35) still contained long, elongated spindle MTs with or without condensed DNA.

Notably, we did observe long spindle MTs even at bMTOCs that were already separated in *mtrap(-)* parasites (20 out of 21 *mtrap(-)* parasites without spindle MT retraction at 30 or 40 mpa, compared to 6 out of 23 at 15 mpa and 0 out of 18 between 20 and 40 mpa in wt parasites). These data suggest that bMTOC separation depends on axonemal motility, which is still present in *mtrap*(-) parasites, while spindle MT shortening and associated genome condensation depend on a different signal that is absent in *mtrap*(-) gametocytes.

### Outside-in signaling is important for spindle microtubule shortening

Previous studies have shown that no membrane rupture is needed for axoneme activation, and axonemes are motile even within intact RBCs^27^, such as in *mtrap(-)* mutants, which fail to lyse outer membranes during male gametogenesis. Our data now show that despite axoneme motility, spindle microtubule shortening is impaired in *mtrap(-)* parasites, suggesting that spindle microtubule retraction depends on host membrane and PVM rupture induced by osmophilic body secretion, rather than on axoneme beating.

As previously shown for other membrane-lysis-inhibited mutants, such as *plp2*(-), we next tested whether *mtrap(-)* parasites could exflagellate and form ookinetes when treated with detergents, which disrupt the RBCM and partially permeabilize the PVM^16,32^. We therefore treated parasites with 0.04 % saponin at 0, 10, or 20 mpa followed by incubation in ookinete medium for 30 minutes. Wt parasites exflagellated normally under all conditions, showing that saponin treatment has no detrimental effect on the parasites. Strikingly, also *mtrap(-)* parasites successfully exflagellated and formed ookinetes at low rates when lysed at 0 mpa but not if saponin was added later, suggesting that early membrane rupture is critical for gamete formation (Figure 6A,B; Supplementary Figure 7A-C).

**Figure 6:**
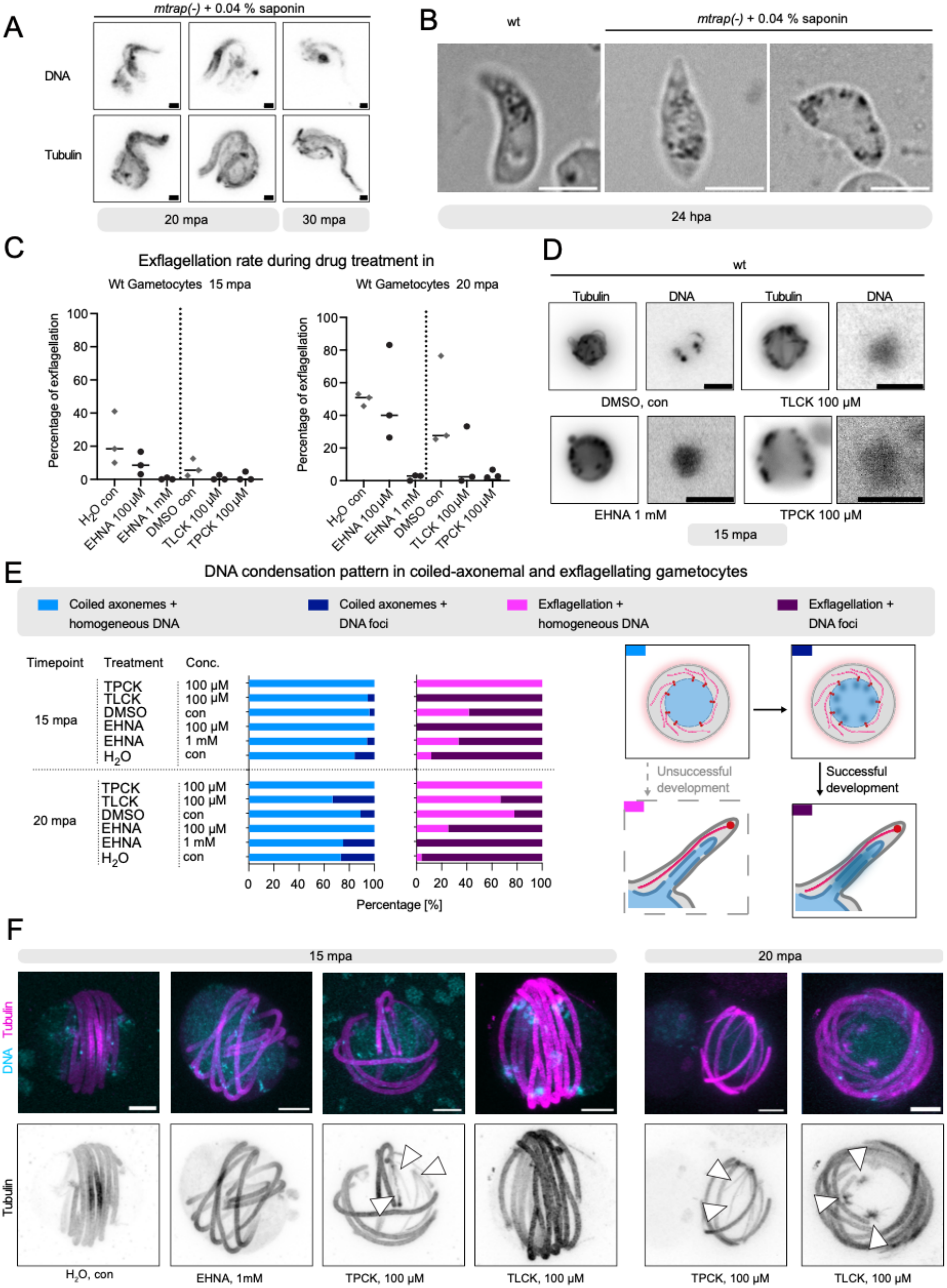
Membrane lysis promotes spindle microtubule retraction and is required for efficient gamete development. A. Maximum-intensity projections of *mtrap(-)* gametocytes at 20 and 30 mpa treated with 0.04% saponin at the beginning of gametogenesis, showing exflagellation. DNA and tubulin are displayed separately in greyscale. Scale bar: 1 µm. B. Wt and *mtrap(-)* ookinetes imaged 24 hours after culture initiation. Wt ookinetes were observed under both control and saponin-treated conditions (Supplementary Figure 7A), whereas *mtrap(-)* ookinetes were detected following saponin treatment at the beginning of gametogenesis. Scale bar: 5 µm. C. Exflagellation of drug-treated and control wt gametocytes at 15 and 20 mpa. Drug treatments are indicated. H₂O or DMSO denotes the vehicle control. Data are from three independent biological replicates, with at least 25 gametocytes analysed per time point and condition in each replicate. Each data point represents the mean percentage of exflagellating gametocytes among at least 25 gametocytes analysed in one biological replicate. D. Representative maximum intensity projections of wt and drug-treated gametocytes (analysed in C) (widefield images). Tubulin and Hoechst signals are displayed separately in greyscale. Scale bars: 5 µm. E. Further quantification of the gametocyte populations analysed in C, showing DNA condensation patterns and axonemal morphology following the indicated drug treatments at 15 and 20 mpa. Gametocytes were classified into four mutually exclusive categories according to DNA condensation and axonemal morphology. The proportions are expressed as percentages of the total number of activated gametocytes analysed for each condition. F. U-ExM images of WT gametocytes treated with the indicated drugs. Images were acquired using a 63× oil-immersion objective and are shown as maximum-intensity projections of z-stacks. The upper panels show merged tubulin (magenta) and DNA (cyan) signals. The corresponding tubulin signal is shown separately in greyscale below to better visualise individual microtubules, axonemes and spindle MTs (indicated with white arrowheads). Scale bar: 5 µm

To further dissect the mechanism driving spindle shortening, we inhibited either membrane lysis or flagellar force generation. We used the protease inhibitors TLCK and TPCK to block exflagellation via inhibition of RBCM rupture in wt *P. berghei* parasites, as previously shown in *P. falciparum*^33,34^. We also applied the dynein ATPase inhibitor EHNA, which suppresses the beating of flagella and hence suppresses axonemal motility^35,36^. We confirmed the effect of the drugs also in *P. berghei,* as we could not observe any flagellar motility after application of EHNA and movement within the gametocytes after activation in the TLCK- and TPCK-treated gametocytes, similar to that observed in the *mtrap(-)* (see methods). Most drug-treated wt gametocytes showed inhibited exflagellation when assessed at 15 and 20 mpa (Figure 6C). To determine whether the observed block in exflagellation was due to a loss of viability or a mechanistic arrest, we assessed cytological markers of activation. Despite the block, the majority of gametocytes remained viable, displaying replicated and condensed DNA as well as assembled axonemes (Figure 6D). In rare cases where exflagellation did occur, we observed nuclear uptake into budding microgametes (Figure 6E), indicating that later stages of gametogenesis remained competent once the mechanical block was bypassed.

Interestingly, spindle microtubule appearance diverged: in EHNA-treated cells (i.e., with inhibited axonemal motility), spindles were observed in both shortened and elongated states, comparable to those seen in untreated controls. In contrast, TLCK/TPCK-treated cells (where membrane lysis was inhibited) predominantly displayed elongated spindles, resembling the phenotype observed for *mtrap(-)* parasites (Figure 6F, Supplementary Figure 8). These observations are consistent with the suggestion that spindle shortening does not depend on axonemal force generation but is linked to physical rupture of the host cell and parasitophorous vacuolar membranes, and that inhibition or delay of membrane lysis may contribute to the persistence of elongated spindles. Together, these findings support a model in which membrane disruption enables an outside-in signaling cascade that licenses spindle shortening with concomitant chromosome separation and ensures proper gamete differentiation. To summarize these findings, we propose a pseudo-timeline of the last steps of gamete formation prior to egress (Figure 7).

**Figure 7:**
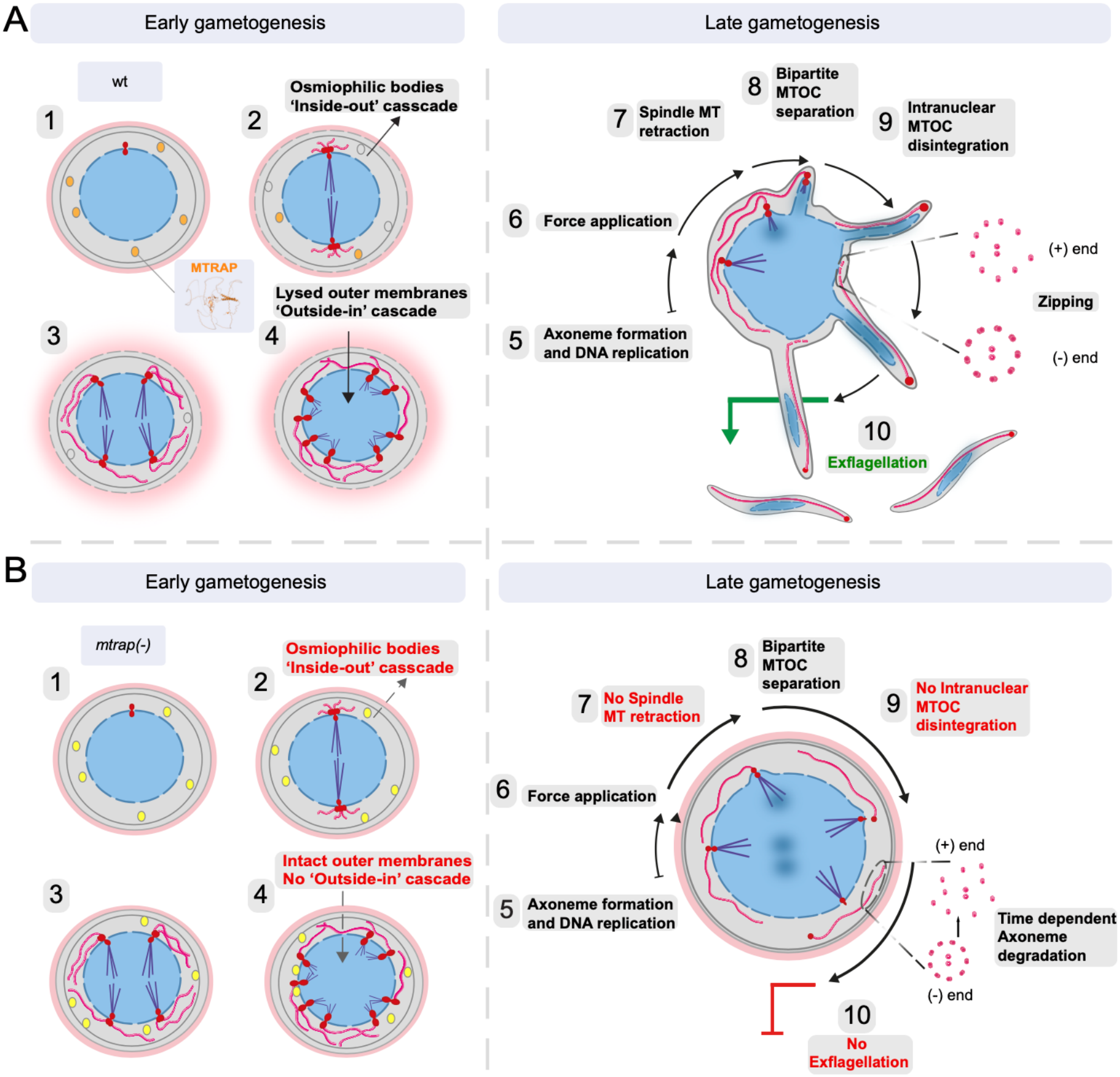
‘Outside-in’ signaling cascade during exflagellation. A. Schematic illustrating a proposed ‘Outside-in’ signaling cascade of gamete formation. In wt gametocytes, three rounds of closed mitosis are associated with the formation of eight axonemes, with bipartite MTOCs nucleating both nuclear spindle MT (violet) and cytosolic axonemes (magenta). Flagellar movement may contribute to pulling on the nuclear membrane via the bipartite MTOC. Osmiophilic bodies (orange/yellow) containing the MTRAP protein are essential for outer membrane lysis. B. In *mtrap(-)* gametocytes, failed lysis of the RBC membrane and parasitophorous vacuole membrane creates a physical barrier that restricts axoneme-mediated nuclear movement, preventing gamete egress. The connection between the basal body and spindle pole body appears disrupted, leaving axonemes free in the cytosol.

## Discussion

The formation of male *Plasmodium* gametes and their egress from host cells is a complex and atypical process. It requires the simultaneous generation of eight axonemes and eight genomes within a single cell and nucleus (achieved by three rounds of replication), host cell lysis, followed by coordinated nuclear fission and gamete formation (Figure 7A). Unlike in canonical flagellated cells, where basal bodies are anchored at the plasma membrane, *Plasmodium* axonemes are assembled from basal bodies anchored at the nuclear envelope. In addition, they appear physically coupled through a nuclear pore-like structure to the intranuclear spindle. This bipartite microtubule organizing center (bMTOC) therefore provides a direct structural connection between the cytoplasmic machinery that forms the axoneme and generates flagellar motility and the nuclear machinery involved in genome replication and segregation. The unique arrangement results in an uncommon mode of axonemal emergence: whereas in canonical flagellated cells the axoneme extends outward ahead of the basal body, in *Plasmodium*, the axoneme extends from the plasma membrane with the basal body leading as it forms the emerging gamete^37^ (Supplementary Figure 9). How axoneme motility, DNA segregation, nuclear fission, and host-cell membrane lysis are coordinated to allow the release of motile, nucleated gametes remains unclear.

Here, we show that separate signaling events lead to flagellar motility, followed by bMTOC rupture and nuclear fission. Our data indicate that axonemal motility and bMTOC rupture can occur without host cell membrane lysis, whereas shortening of the final set of spindle MT and efficient DNA condensation followed by nuclear fission require lysis of the surrounding membranes and are associated with gamete egress. Thus, completion of gamete formation appears to depend not only on axonemal activity but also on an outside-in signal associated with disruption of the membranes surrounding the intracellular parasite. This suggests that *Plasmodium* traded the presence of checkpoints for a highly coordinated sequence of extracellular, cytoplasmic, and nuclear events.

Prior work showed that axonemes can beat in mutant parasites that cannot egress^19^, yet little data is available that investigated the fate of the nucleus in such parasites. Our ultrastructural and U-ExM observations show that the parasite nucleus only undergoes nuclear fission in wt but not in egress-impaired (*mtrap(-)*) parasites that cannot lyse the surrounding membranes, i.e., the PVM and the RBCM. In both wt and *mtrap(-)* parasites, we observed the electron-dense linker connecting the BB to the intranuclear MTOC through the nuclear envelope. The linker could also be elongated or associated through the nuclear pore to the intranuclear MTOC when the bMTOC was separated (Figure 5A). These configurations are consistent with mechanical stress being transmitted through the bMTOC during axoneme-based movement, suggesting that the axoneme applies a force to the nuclear envelope, possibly aiding nuclear fission (Figure 2B; Supplementary Figure 2; Figure 7A6). Thus, bMTOC rupture and nuclear fission are separable events, with bMTOC rupture being essential for egress but not sufficient to drive nuclear fission. For nuclear fission, likely a combination of axonemal push on the BB and an association of the nucleus to the axoneme are necessary. Such an association was recently suggested in the form of dense connections^9^, although we could not confirm these in our tomograms.

The ultrastructural and U-ExM data further reveal distinct stages of axoneme organization during gametogenesis. As axonemes form, most display the canonical 9+2 organization near the basal body but show splayed doublets at the distal end. This suggests that axonemes form by a “zipping” mechanism that joins the doublets together. A zipping mechanism is supported by recent data showing the addition of dyneins to the doublets from the basal body^29^. This process appears not very reliable, as we also observed aberrant arrangements ranging from 5+0 to 10+2 (Supplementary Figure 3C), consistent with previously reported structural heterogeneity^38,39^. In *mtrap(*-) parasites, later time points showed increasingly disorganized axonemes (Supplementary Figure 2), with distal regions displaying splayed doublets and a transition from doublets to singlets (Supplementary Figure 3C; Supplementary Figure 5E). Notably, splayed doublets were also present in wt axonemes pushing against the plasma membrane at the base of emerging gamete buds at 20 mpa (Figure 3C,D), indicating that complete axonemal organization is not required for the onset of motility or membrane penetration. The later appearance of splaying and doublet-to-singlet transitions in *mtrap(-)* parasites may therefore reflect incomplete axoneme maturation or the onset of axonemal disintegration. Whether these structural transitions are actively regulated by axonemal proteins or reflect the kinetics of microtubule assembly and stabilization remains unresolved.

How the motile axonemes help to facilitate the uptake of the nuclear protrusion and incorporate it as the progeny nucleus of the forming male gamete is not clear. To understand this better, we investigated nuclear protrusions associated with axonemes. In wt parasites, we found long spindle MTs early during gametogenesis, but these were no longer detectable within nuclear protrusions associated with emerging gametes (Figure 4; Figure 5C). Importantly, no spindle MT were detected in the whole-volume reconstruction of a wt gametocyte at 20 mpa. In contrast, *mtrap(-)* parasites retained long spindle MT across the examined time points, including in cells containing either intact or ruptured bMTOCs (Figure 2B; Figure 5A; Figure 5C). This suggests that a signal, possibly occurring through rupture of the parasite surrounding membranes, leads to spindle retraction and licenses gamete egress. Consistent with this, inhibition of membrane rupture in wt parasites with TLCK and TPCK resulted in predominantly long spindle MT. In contrast, inhibition of axonemal motility with EHNA did not interfere with spindle MT retraction (Figure 6C-F; Supplementary Figure 8). Intriguingly, axonemes could also form tunnels through the nucleus while the nuclear envelope remained otherwise intact in *mtrap(-)* parasites (Supplementary Figure 3A,B), demonstrating that substantial axonemal movement and nuclear deformation can occur without spindle MT retraction. These observations argue that spindle MT retraction is not simply a consequence of axonemal force generation or bMTOC disruption, or the conclusion of DNA replication. Instead, spindle retraction appears to be associated with an egress-dependent transition, raising the possibility that membrane lysis or a downstream consequence of membrane lysis provides an additional signal for spindle retraction.

Understanding the relationship between spindle MT retraction and DNA organization is essential for distinguishing the processes that drive chromosome segregation from those that facilitate the incorporation of genetic material into forming gamete nuclei. Spindle retraction is likely leading to the packaging of chromosomes into daughter nuclei. Condensation and genome segregation can occur independently of DNA incorporation into physically separated nuclei. This distinction is important because DNA segregation into DNA foci and nuclear partitioning during gametogenesis are not equivalent processes. Indeed, DNA foci could be found in wt parasites associated with retracted spindles at 15 mpa. DNA foci formation occurred either before or together with spindle MT retraction, suggesting that these processes occur within the same developmental window. DNA foci were not found in mutant parasites at the same time after activation, and only appeared later in a subset of the egress-impaired parasites. This indicates that condensation is not completely abolished, but its formation is delayed if membranes are not ruptured relative to wt parasites (Figure 1C,D; Supplementary Figure 2). However, in the absence of dynamic imaging data, which is hard to achieve with the necessary resolution, a direct causal relationship between DNA condensation and spindle MT retraction can currently only be inferred. Nevertheless, these data suggest that spindle MT retraction facilitates DNA foci formation and chromosome uptake into the forming gamete nuclei.

The functional relationship between membrane disruption and gametogenesis was further supported by the treatment of *mtrap(-)* parasites with saponin, which induced host cell lysis artificially. This permitted DNA foci formation, nuclear uptake, exflagellation, and subsequent ookinete formation, but only when treatment was initiated at the start of gametogenesis (Figure 6A,B; Supplementary Figure 7). Early membrane disruption therefore partially bypassed the developmental block in *mtrap(-)* parasites, indicating that membrane lysis contributes to gametogenesis beyond simply releasing fully formed gametes. The rescue of DNA foci formation, nuclear uptake, and exflagellation by saponin treatment, and subsequent ookinete development demonstrates that the mutant gametogenic program retains the capacity to progress when the block of membrane rupture is bypassed (Figure 6A,B; Supplementary Figure 7). A similar rescue of an egress-defective phenotype following membrane disruption has been reported for PLP2-deficient parasites^16^, suggesting that membrane rupture may influence sexual-stage progression more broadly. The inability of later saponin treatment to produce the same rescue further indicates that membrane disruption must occur within a defined developmental window. Because the rescue was incomplete, however, this crude (saponin-induced) membrane rupture alone is unlikely to recapitulate all events of physiological egress. Rather, these experiments indicate that membrane disruption can provide a permissive input that enables progression through the later stages of gamete formation and transmission.

Together, these observations support a model in which male gametogenesis is governed by the integration of two distinct mechanical and membrane-dependent processes (Figure 7): Gametogenesis starts with a single bMTOC connecting the BB and intranuclear MTOC through a nuclear pore, while MTRAP-containing osmiophilic bodies are present in the cytoplasm (Figure 7A1). During the separation of the bMTOC into two entities that start the formation of axonemes and spindle MT formation during the first round of DNA replication^40^, the osmiophilic bodies are secreted^15^, resulting in the lysis of the PVM (Figure 7A2). Following this, another separation event of the bMTOC occurs, yielding four bMTOCs, each of which is the basis for two axonemes, and the second round of DNA replication takes place while the host cell membrane is being lysed (Figure 7A3). The lysis of the membranes surrounding the parasite leads to an outside-in signaling event; the bMTOCs separate again, resulting in 8 bMTOCs, each with one associated axoneme, and the last/third round of DNA replication takes place (Figure 7A4). As the doublet microtubules grow from the basal body, they are progressively zipping together into a functional axoneme. At the end of these three rounds of endomitosis, axoneme formation and DNA replication are complete (Figure 7A5). At approximately 10 mpa, the onset of axoneme motility starts, with the flagellum applying force to the bMTOC through beating (Figure 7A6). Spindle MT retraction and DNA foci formation are taking place, and a nuclear protrusion is being formed, which facilitates the separation of the genome (Figure 7A7). During the force application of the flagellum, the BB and intranuclear MTOC start to separate, and the intranuclear MTOC disintegrates while the nuclear protrusion is still connected to the primary single nucleus of the gametocyte (Figure 7A8-9). During exflagellation, the axoneme pushes, with the basal body leading into the plasma membrane, with the nucleus possibly laterally attached to the microtubules. As the axoneme has reached its final length, it is pushing outwards at the exit site of the forming gamete, while the nucleus of the male gamete is starting to separate from the main nucleus via nuclear fission, and now the gametes emerge from the gametocyte (Figure 7A10). Note that in the final gamete, no spindle MTs are present anymore. In the *mtrap(-)* mutant, the osmiophilic bodies lack the MTRAP protein, and lysis of the surrounding membranes does not take place, while many other events are not disturbed (Figure 7B1-4). During the final steps of gametogenesis, the egress-impaired parasite does not retract its spindle MTs, DNA foci formation is delayed, and the axonemes trapped in the gametocyte start to degrade over time in the gametocyte; no gametes are formed, and transmission is fully blocked (Figure 7B4-10).

In conclusion, the ability of early artificial membrane disruption to partially restore these downstream events and permit exflagellation and ookinete development suggests that rupture of the PVM and RBCM provides an outside-in developmental signal needed during the final stages of gametogenesis. Thus, rather than a single mechanically driven pathway in which axonemal activity directly produces nuclear fission, our data support a model in which axonemal forces and membrane-dependent signaling act at distinct stages to coordinate the production of nucleated, motile gametes. Defining how membrane disruption is sensed and how this information is transmitted to the nuclear machinery will be important for understanding how egress is coupled to genome segregation during *Plasmodium* transmission.

## Materials and Methods

### Ethics statement

Animal experiments were performed according to Federation of European Laboratory Animal Science Associations (FELASA) and Society of Laboratory Animal Science (GV-SOLAS) guidelines and approved by the responsible German authorities (Regierungspräsidium Karlsruhe). Mice were obtained from Janvier or Charles River Laboratories and kept in the dedicated animal facility of Heidelberg University according to current guidelines (3 mice per cage, ad libitum food and water, environmentally enriched cages).

### Animals and parasites

Female 4–6-week-old Swiss CD1 mice from Janvier or Charles River laboratories were used to propagate parasites and to generate gametocytes. The following *P. berghei* lines were used in this study: *P. berghei* wt ANKA strain^22^ and *P. berghei* ANKA; wt Pb473, a *P. berghei* ANKA line expressing RFP from the hsp70 promoter (gift from K. Huges and A. Waters). In addition, we also investigated *mtrap(-)* parasites^19^ generated previously. Both wild-type lines were used as controls in different experiments, as the RFP-expressing line has no reported phenotypic differences compared with the parental wild-type strain.

*P. falciparum* parasites of the wt NF54 strain^23^ and *mtrap(-)* mutant^20^ were cultivated in human A+ RBCs in RPMI1640/HEPES medium supplemented with 10% v/v heat-inactivated human A+ serum, 50 µg/ml hypoxanthine, and 10 µg/ml gentamicin. For the cultivation of the *mtrap(-)* mutant parasite line, the medium was further supplemented with the selection drug WR99210 at a final concentration of 2.5 nM. Cultures were kept at 37°C in an atmosphere of 5% O_2_ and 5% CO_2_ in N_2_. Human serum and erythrocyte concentrates were obtained from the Department of Transfusion Medicine, University Hospital Aachen, Germany. Donor sera and blood samples were pooled and anonymized. Work with human blood was approved by the Ethics Commission of the RWTH University Hospital (EK 007/13).

### Gametocyte preparation and fixation

Mice were intraperitoneally (i.p.) injected with either wt or *mtrap(-)* parasite line. When a parasitemia over 2% was reached, a fresh blood transfer was performed. A new mouse was infected i.p. with 20 Mio. parasites or intravenously (i.v.) with 4 Mio. parasites from the donor mouse. The parasitemia of infected mice was determined via blood smear, and an exflagellation assay was performed. The blood of the mice was collected via heart puncture. The weight of the animal was determined prior to the heart puncture. Mice were generally killed by cardiac puncture after ketamine/xylazine-induced full anaesthesia. After the mouse lost all reflexes, a heparin-coated needle and syringe were used to bleed the mice by cardiac puncture. The infected blood was transferred into 5 mL of schizont media in a 50 mL tube (pre-warmed to 37°C). To avoid activation during purification, the sample must be kept at 37°C. The blood was underlaid with 5-6 mL of 49% Nycodenz. The gradient was centrifuged at 1,500 rpm at 37°C for 25 min and placed back into the water bath. The gametocyte-containing interface was transferred into a new 15 mL tube and centrifuged at 1,500 rpm at 37°C for 5 min. The pelleted gametocytes were fixed, activated, or left non-activated. Fixation was performed with a 1:1 dilution of cells in ookinete medium or PBS and 4% PFA/0.0075% Glutaraldehyde in PBS. The sample was fixed for 30 min at 37°C, pelleted, and stored in PBS at 4°C. For activation, the gametocyte pellet was resuspended in ookinete medium (19°C) and activated for the desired amount of time (typically 10 to 40 mpa). After activation, the gametocytes were fixed as described above. *P. falciparum* gametocyte enrichment was performed by Percoll gradient centrifugation as described previously^41^. In vitro activation of gametocytes was performed by incubating mature gametocytes in 100 µM xanthurenic acid dissolved in 1% v/v 0.5 M NH_4_OH/ddH_2_O at room temperature. Parasites were fixed as described above.

### U-ExM

U-ExM was performed as previously described^42^. Gametocytes were activated between 0 and 40 mpa and fixed at 37°C for 30 minutes using 4% paraformaldehyde (PFA) and 0.0075% glutaraldehyde (GA) mixed 1:1 with the respective ookinete medium (RPMI supplemented with 20% (v/v) FCS, 50 µg/ml hypoxanthine, and 100 µM xanthurenic acid, adjusted to pH 7.8 – 8.0). Following fixation, cells were washed and stored in PBS. For sample preparation, cells were seeded onto poly-D-lysine-coated coverslips and incubated for 3.5 hours at 37°C in formaldehyde/acrylamide (FA/AA) solution (0.7% FA and 1% AA in 1x PBS) for protein cross-linking. Samples were subsequently embedded in a polymerized gel consisting of a monomer solution (sodium acrylate 23% w/v, acrylamide 10% w/v, and N, N′-methylenbisacrylamide 0.1% w/v in 1x PBS) and incubated for 1 hour at 37°C in a humid chamber. Coverslips were then transferred to denaturation buffer (SDS 200 mM, NaCl 200 mM, and Tris-BASE 50 mM in ddH_2_O) until gel detachment occurred, followed by incubation in fresh denaturation buffer for 90 minutes at 95°C. Gels were expanded overnight in water, and the expansion factor was determined at approximately 4,3x across the gels. A 1 cm² gel piece was excised and incubated in PBS prior to primary antibody staining (1:250) in 3% BSA/PBS over the weekend at 4°C with shaking. After washing with PBS containing 0.5% Tween-20, gels were incubated with secondary antibodies (1:250) and Hoechst (1:250) diluted in 3% BSA/PBS for 2.5 hours at 37°C with shaking. Following additional washing steps, gels were stained with NHS-ester dye and subsequently re-expanded in ddH_2_O. Imaging was performed using an Airyscan 2 microscope, followed by Airyscan post-processing. In all U-ExM images, scale bars represent the dimensions of the acquired images and have not been adjusted to account for the approximately 4.3-fold expansion factor.

### Saponin-treatment of gametocytes

For the saponin treatment, a fresh 0.004 % saponin in PBS solution was prepared before each experiment. Gametocytes were maintained at 37 °C before treatment to prevent premature activation. Parasites were treated with 0.04% saponin solution at 0, 10, or 20 mpa, followed by vortexing for 60 seconds. After treatment, samples were washed with fresh ookinete medium and transferred to 19 °C to allow activation. Parasites were then incubated in ookinete medium at 19 °C for 30 minutes before either being transferred to ookinete culture conditions or fixed for immunofluorescence assay (IFA) to assess exflagellation. Ookinete development was analyzed after 24 hours of culture following purification using a 63 % Nycodenz gradient. The purified ookinetes were images at a wide-field microscope and for each condition at least 60 fields of view were investigated for each biological replicate and condition.

### Drug-induced exflagellation inhibition

Drug-induced inhibition of exflagellation (n=3) was performed using the *P. berghei* ANKA; wt Pb473 line. The exflagellation inhibitors erythro-9-[3-(2-hydroxynonyl)]adenine (EHNA), tosyl-L-lysyl-chloromethane hydrochloride (TLCK), and tosyl-L-phenylalanyl chloromethyl ketone (TPCK) were used. EHNA was prepared in H₂O at final concentrations of 100 µM and 1 mM, whereas TLCK and TPCK were prepared in DMSO and used at a final concentration of 100 µM. Gametocytes were activated in ookinete medium containing the respective inhibitor concentrations. Parallel solvent controls using H₂O and DMSO were included for each experiment. Motility during exflagellation was assessed using a Zeiss Axio Star light microscope with transmitted-light (bright-field) microscopy at 40× magnification. For each biological replicate, at least two independent assessments were performed, examining 30 fields of view and at least 1,000 RBCs. Following drug treatment and activation, gametocytes were fixed as described above for subsequent analysis of exflagellation inhibition with an immunofluorescence assay.

### Immunofluorescence assay

We performed immunofluorescence of gametocytes and gametes as described before^43^. Gametocytes were infected either with 20 × 10⁶ iRBC i.p. and bled 3 days later, or with 10 × 10⁶ iRBC i.p. and bled 4 days later. The blood was immediately stored at 37 °C, and 100 µl of blood was transferred to 400 µl of pre-warmed schizont medium for the non-activated sample. To activate gametogenesis, 100 µl of blood was incubated with 400 µl of ookinete medium at 19 °C. At the indicated time points (between 10 and 40 mpa), gametogenesis was stopped by adding fixative. All cell suspensions were fixed by adding an equal volume of 4% PFA/0.0075% glutaraldehyde in PBS and incubating for 30 min at 37 °C. Cells were washed once with 1 mL PBS and permeabilised for 15 min at RT in 125 mM glycine/0.1% Triton X-100 in PBS. After blocking in 3% BSA/PBS for at least 1 h at RT, cells were incubated with primary antibodies for 4 h at RT or overnight at 4 °C. Cells were washed three times for 10 min with 1% BSA/PBS, followed by incubation with secondary antibodies for 1–2 h at RT. Cells were then washed three times for 10 min with 1% BSA/PBS, with Hoechst-33342 added to the second wash at a final concentration of 10 µg/mL. Cells were pelleted, and 2 µl of the cell pellet was placed on a glass slide and covered with a coverslip. Cells were imaged using a Zeiss Axiovert 200M fluorescence microscope, a Zeiss LSM900 microscope equipped with an Airyscan detector and a Plan-Apochromat 63×/1.4 oil immersion objective, or a Zeiss CellDiscoverer 7 fluorescence microscope using a 50× water immersion objective.

### Antibody staining

The primary antibody used was mouse anti-tubulin (1:1000 dilution, Sigma-Aldrich, T5168-2ML). Secondary antibodies used were Alexa-488-anti-mouse (Invitrogen, A11029) at a 1:1000 dilution. For visualization of the RBCM, the antibody Ter-119::Alexa488 (Biolegend 0.5mg/mL; 1/1000) was used. Additional dyes used were Hoechst-33342 and Alexa Fluor™ 647 NHS-Ester (Succinimidyl Ester) (A20006).

### Sample preparation for EM

Gametocytes were activated and purified as described in the previous sections. Purified gametocytes were pelleted and chemically fixed in 2% paraformaldehyde and 2% glutaraldehyde in 100 mM sodium cacodylate buffer at 4 °C overnight. Fixed samples were washed three times in 100 mM sodium cacodylate buffer at room temperature (RT) for 5 min each. Secondary fixation was performed in 1% osmium tetroxide in 100 mM sodium cacodylate buffer on ice for 60 min. Samples were subsequently washed twice in 100 mM sodium cacodylate buffer at RT for 5 min and twice in ddH₂O at RT for 5 min, followed by contrasting with 1% uranyl acetate in ddH₂O at 4 °C overnight.

On the following day, samples were washed twice in ddH₂O at RT for 10 min and dehydrated through an ascending acetone series (30%, 50%, 70%, and 90%) for 10 min each, followed by two incubations in 100% acetone for 10 min at RT. Samples were then transferred into Spurr resin solution (23.6% epoxycyclohexyl-methyl-3,4-epoxycyclohexylcarboxylate (ERL), 14.2% ERL-4206 plasticizer, 61.3% nonenylsuccinic anhydride, and 0.9% dimethylethanolamine) through sequential incubation in increasing concentrations of Spurr resin (25%, 50%, and 75% in acetone) at RT for 60 min each, followed by immersion in 100% Spurr resin at RT overnight and subsequent polymerization at 60 °C for at least 48 h. Embedded samples were sectioned using an ultramicrotome (LEICA EM UC7, Leica Microsystems GmbH). Serial sections of 200 nm thickness were collected for electron tomography.

Subsequent experiments employed modified fixation and embedding conditions using 4% paraformaldehyde and 1% glutaraldehyde in 100 mM PHEM buffer (60 mM PIPES, 25 mM HEPES, 10 mM EGTA, and 2 mM MgSO₄), with fixation and embedding performed using a BioWave Pro+ microwave system (PELCO, Fresno, CA). Samples were cooled on ice during microwave-assisted processing. The EM and ss-ET datasets presented in this study were prepared using the original protocol described above.

### Acquisition of EM tilt series

A male gametocyte-infected RBC appearing continuously in the serial sections was selected, and then its position in each section was saved in a grid map. The selected cell was imaged in up to four quadrants with a consistent overlapping region. The grid was unidirectionally rotated from + 60° to -60° with a constant 2° increment, resulting in 61 images per tilt series. Imaging was done using a 200 kV FEI TECNAI G2 F20 TEM at between 7,800x and 11,500x magnification. Microscope and CCD settings were monitored and adjusted with SerialEM software^44^. To accommodate changes in contrast caused by larger tilt angles, exposure time was adjusted automatically to keep overall exposure between 7,500 and 11,000 counts per image.

### Tomographic reconstruction and segmentation using IMOD

Tomographic processing of the individual tilt series was carried out using the Etomo subprogram of the IMOD 4.11.25 software package^24^. 2D images of the respective tilt series were used for the volumetric reconstruction of the sections. Extreme pixel values caused by X-rays generated in the sample were removed, and corrupted images were excluded from the calculation process. To perform coarse alignment, cross-correlation was calculated to define X- and Y-translations used to align consecutive images of a tilt series properly. The alignment procedure was then refined in an additional step when a fiducial model based on the previously aligned stack was generated by the patch tracking method. Thereby, quadratic patches of n by n pixels (n between 100 and 500) in size were distributed by default on each image of the tilt series. Centre pixels of analogue patches were then calculated consecutively by cross-correlation throughout each image. The resulting paths of patch centers were illustrated as individual contours. Depending on the extent to which each patch was shifted within itself across the images, those contours were either smooth or shaky. This was displayed by the contour-wise calculation of a residual. To achieve an appropriate alignment, the program detected shaky contours indicated by large residuals. These were then deleted manually one after another until the residual mean attained a value of less than one. Three subtomograms were created of the top, middle, and bottom parts of the tomogram viewed from the XY-plane. Considering these from the XZ-plane view, slight tilts became recognizable, and the top and bottom surfaces of the sample in each sub-tomogram needed to be defined by contours. Based on the obtained contour model, the program computed the required rotation and shift of the reconstruction to generate a fully aligned image stack, characterized by smoother image transitions when rotating around the Y-axis, in contrast to the previous coarse-aligned stack. The full aligned image stack was used for final reconstruction, which was performed by weighted back projection. Following the 3D reconstruction of the individual serial EM sections, the tomograms were merged to create a total volume of the sample. The acquired tomograms were supermontaged along the X- and Y-axes. For a coherent volume of the sample, the subtomograms were stacked along the Z-axis. The final volume was used for manual surface rendering and segmentation of structures in 3Dmod, a subprogram of IMOD^24^.

## Software

Most data were plotted and analysed in GraphPad Prism (v10.4.2)^45^. ZEN Blue 3.01 software (RRID:SCR_013672) was used for the post-2D or 3D Airyscan processing with automatically determined default Airyscan. All images were further processed in FIJI (v2.16.0)^46^. Protein structure predictions were performed using AlphaFold2^47^. Structures were visualised using PyMOL (v2.1). EM tomograms were joined and reconstructed using IMOD^24^.

## Data availability

All data have been made available in the manuscript. All other data are included in the Article and the supplementary information. Source data will be provided for this paper. The ss-ET raw data will be deposited in an EMPIAR repository.

## Author contributions

Conceptualization: YSA, FF

Methodology: YSA, FF, FH, GP

Investigation: YSA, LPD, BH, DA, AB, SB, PE, SH, PK, NM, LS

Technical support: MC, CF

Formal analysis: YSA Visualization: YSA

Funding acquisition: FF, FH, GP

Supervision: YSA, FF, FH Writing – original draft: YSA, FF

## Acknowledgements

We thank Steffi Gold for help in EM preparations and FH and GP for comments on the manuscript. This project was funded by the Deutsche Forschungsgemeinschaft (DFG, German Research Foundation) – project numbers 240245660 and 531930468 – SFB 1129, SPP 2225 Exit pathways of intracellular pathogens (FR2140/12-1 and FR2140/12-2 to FF; PR905/19-1 and PR905/19-2 to GP), and FR2140/10-1. YSA and BH are members of the Heidelberg Biosciences International Graduate School (HBIGS). We acknowledge the microscopy support from the Infectious Diseases Imaging Platform (IDIP) at the Center for Integrative Infectious Disease Research and are grateful for the generous use of the microscopes at the Electron Microscopy Core Facility (EMCF) of Heidelberg University. We thank Lea Herzel, Meret Hopf, Christian Simon, Mariza Matejcek, and Nadine Renner for their work supporting the data reported in this paper. The funders had no role in study design, data collection, and interpretation, or the decision to submit the work for publication.

## Disclosure and competing interests statement

The authors declare that they have no conflict of interest.

## Notes

### Competing Interest Statement

The authors have declared no competing interest.

