## Supplementary Figures + Legend + Video Legend for "Host cell membrane lysis modulates parasite spindle microtubules during *Plasmodium* microgametogenesis"

### Supplementary Figure and Video legends:

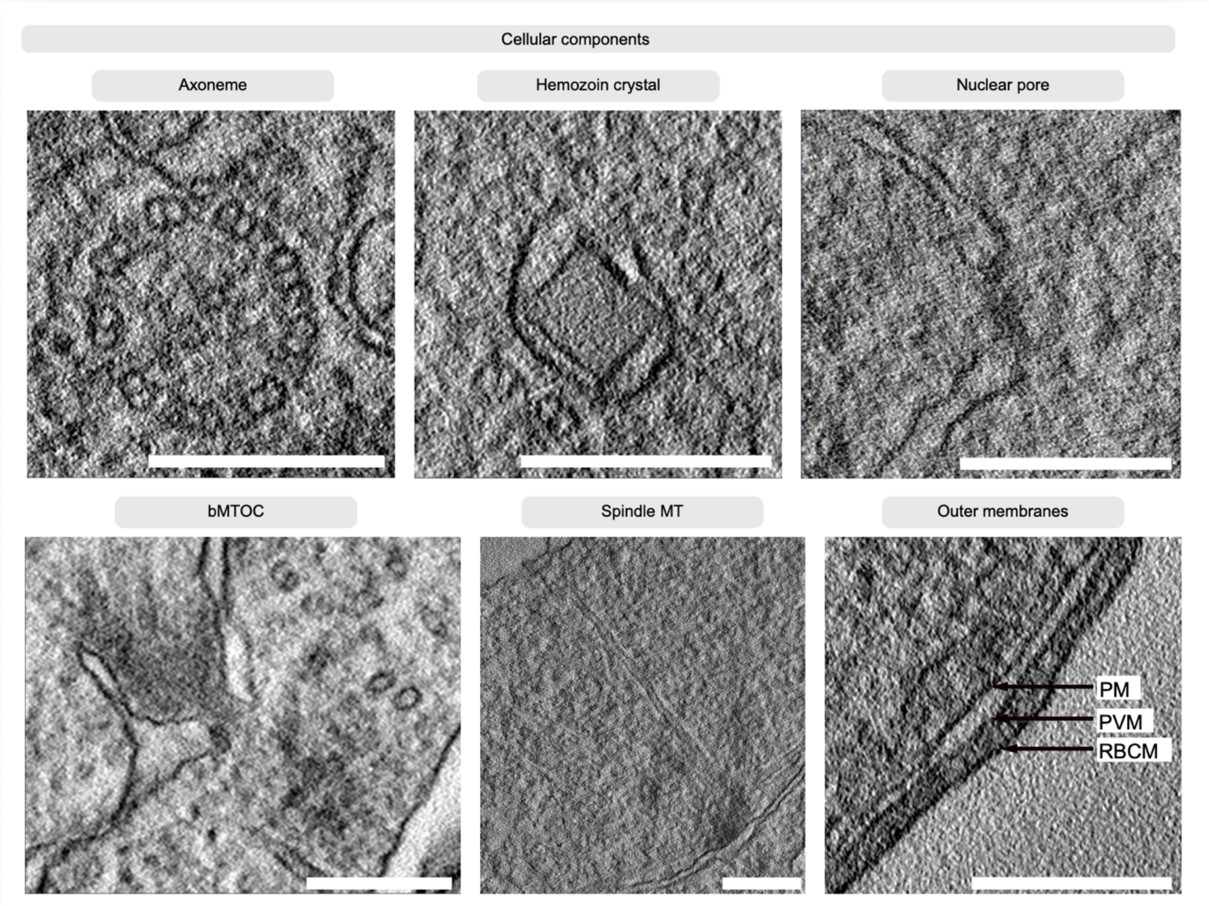



**Supplementary Figure 1: Cellular components within the ss-ET datasets.**

Exemplary images of different cellular components in ss-ET. Each image consists of projections from 10 stacked images for better visualization. Cellular components were taken from the seven ss-ET datasets presented in the paper. PM: parasite plasma membrane, PVM: parasitophorous vacuolar membrane, RBCM: red blood cell membrane. Scale bars: 200 nm.

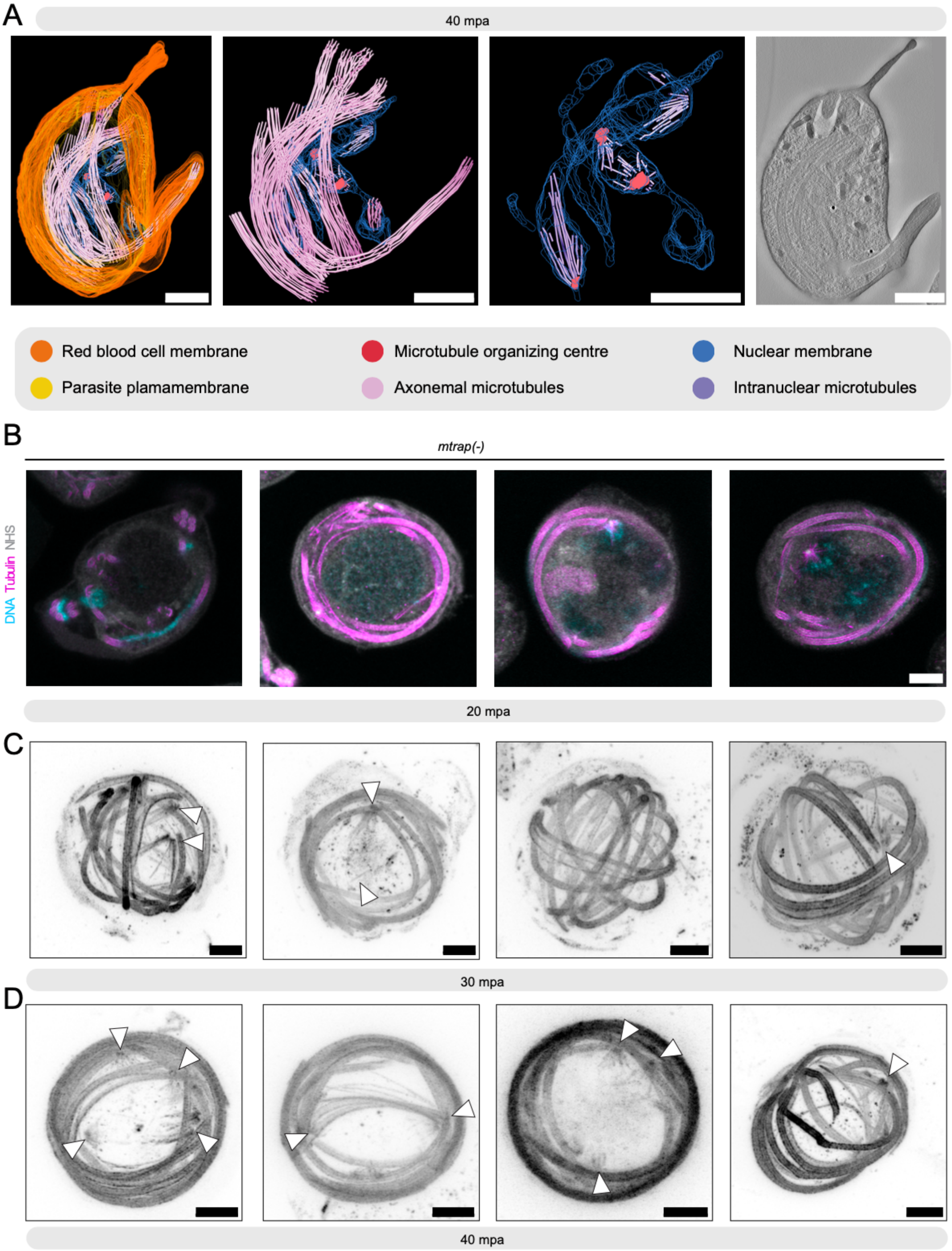


**Supplementary Figure 2: Nuclear deformation and spindle retention in *mtrap(-)* gametocytes.**

A. Representative serial-section electron tomography images of *mtrap(-)* parasites fixed at 40 mpa. Greyscale tomograms and corresponding surface renderings show nuclear envelope deformation and the formation of distinct nuclear sub-compartments. Spindle MTs remain elongated and do not retract.

B. Representative U-ExM images of *mtrap(-)* gametocytes at 20 mpa showing failed exflagellation within the RBC and examples of the consistently observed nuclear morphology. NHS-ester signal is shown in grey, tubulin in magenta, and DNA in blue. Single z-slices. Scale bar: 5 µm.

C: Representative U-ExM images of *mtrap(-)* gametocytes at 30 mpa. Maximum-intensity projections of z-stacks acquired using a 63× oil-immersion objective. Tubulin is shown in greyscale. Spindle MTs are highlighted with white arrowheads. Scale bar: 5 µm.

D: Representative U-ExM images of *mtrap(-)* gametocytes at 40 mpa. Maximum-intensity projections of z-stacks acquired using a 63× oil-immersion objective. Tubulin is shown in greyscale. Spindle MTs are highlighted with white arrowheads. Scale bar: 5 µm.

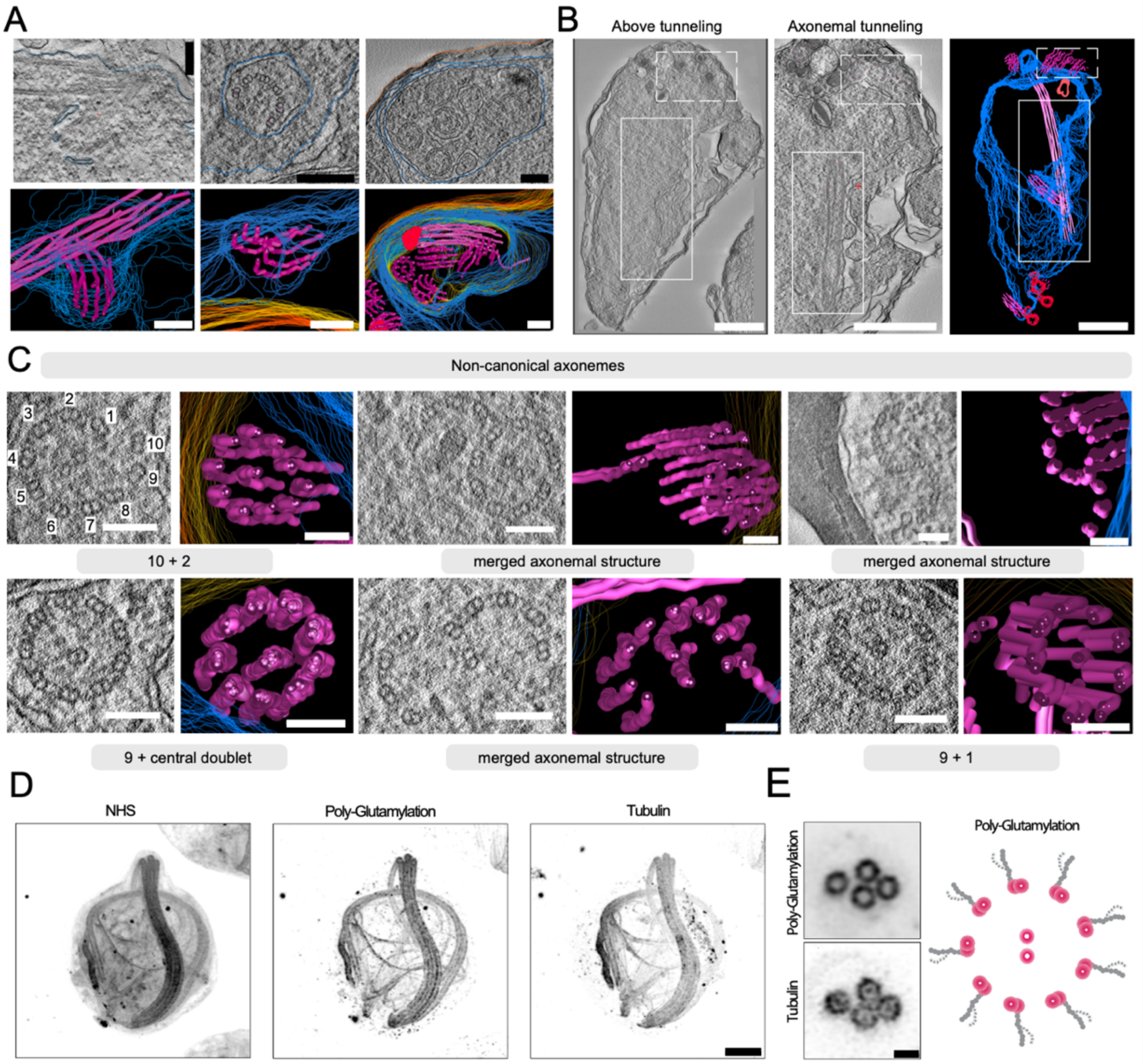


**Supplementary Figure 3: Nuclear tunneling and diversity of axonemes in *mtrap(-)* parasites**

A. Examples of short nuclear tunnels by either a single partial axonemal structure or multiple axonemes. Nuclear envelope (blue), axoneme (magenta), BB (red), RBCM (orange), PVM (yellow). Scale bars: 200 nm.

B. Examples of axonemes tunneling the nucleus and showing different arrangements of axonemal MTs as indicated. Left: top view of tunneled nucleus. Middle: Different z-position where an axoneme inside the nucleus is visible. Right: Surface rendering of tunneled nucleus. Projections from selected sections with indicated features. Nuclear envelope traced in blue, axonemes depicted in magenta. Whole cell is shown in Figure 2E. Scale bar: 1 µm.

C. Examples of non-canonical axonemal structures within the *mtrap(-)* parasite lines between 20 and 40 mpa. 10+2 with numbered doublets. Left: Grey-scale projection from 10 images for better visualization and contrast. Right: Surface rendering of axonemal structures in magenta. Scale bars: 100 nm.

D. Ultrastructure expansion microscopy (U-ExM) of *mtrap(-)* parasites at 20 minutes post-activation. NHS-ester, tubulin, and polyglutamylation signals are displayed as individual grayscale images. Scale bar: 5 µm.

E. Expanded axonemes co-stained for polyglutamylation and tubulin. The central pair MT lack polyglutamylation, indicating a distinct post-translational modification compared to the outer doublets. Right: Schematic model of axonemal post-translational modifications derived from U-ExM data.

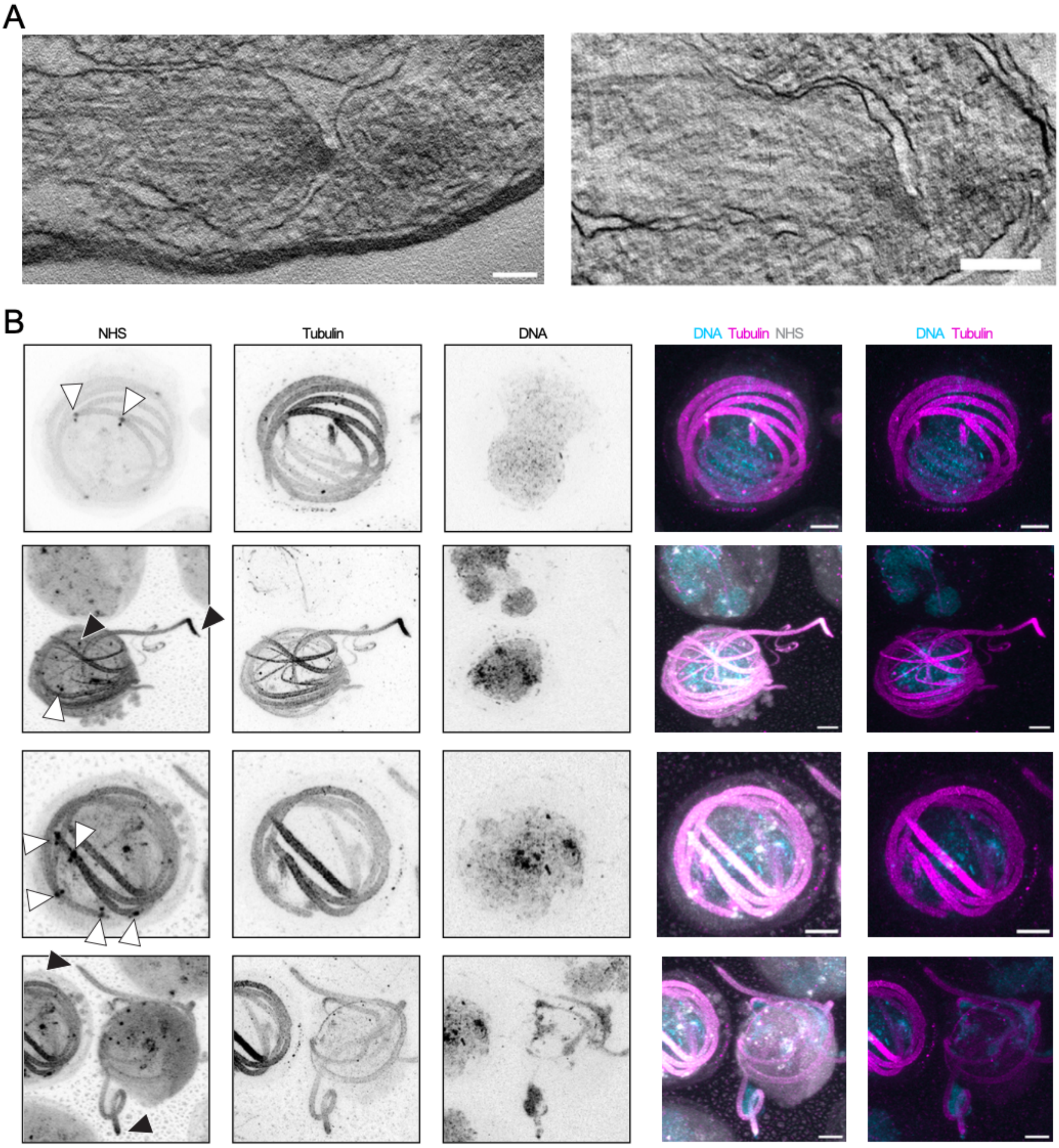



**Supplementary Figure 4: Remodeling of the bipartite MTOC during *P. berghei* gametogenesis**

A. Representative ss-ET image of the intact bipartite microtubule-organising centre (bMTOC) in the *mtrap(-)* line, showing the nuclear MTOC extending through a nuclear pore to connect with the basal body in the cytoplasm. Scale bar: 200 nm.

B. Representative U-ExM images of wt gametocytes. Maximum-intensity projections of z-stacks are shown. NHS-ester, tubulin, and DNA signals are shown individually in greyscale, along with a merged image. A second merged image shows tubulin in magenta and DNA in cyan. An intact bMTOC (white arrowheads) is observed in non-exflagellating gametocytes, whereas disruption of the bMTOC (black arrowheads) is observed during exflagellation. Scale bars: 5 µm.

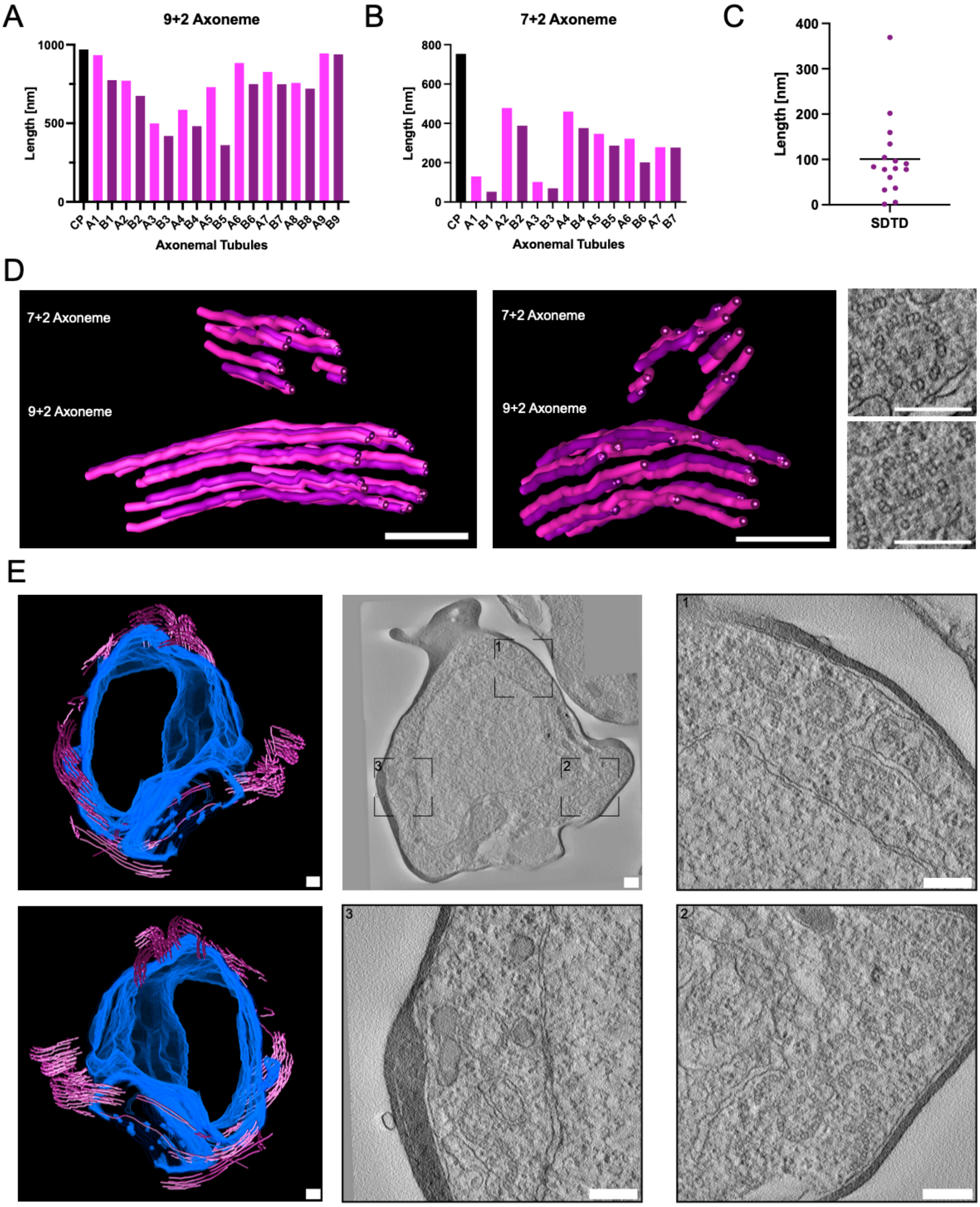



**Supplementary Figure 5: Singlet to doublet transition and axonemal degradation**

A. Measured lengths of the central pair (CP) and the A- and B-tubules from a 9+2 axoneme of an *mtrap(-)* gametocyte.

B. Measured lengths of the central pair (CP) and the A- and B-tubules from a 7+2 (B) axoneme of an *mtrap(-)* gametocyte.

C. Measurements of the distance between the ends of the A- and B-tubules forming axonemal (SDTD: Single to doublet transition distance) doublets in the 9+2 and 7+2 axonemes shown in (A) and (B), respectively.

D. Surface-rendered models of the axonemes shown in (A–C) in different orientations. Greyscale images represent projections of 10 consecutive sections. Scale bars: 200 nm.

**E.** Surface rendering of an *mtrap(-)* gametocyte fixed at 40 mpa visualised from two sides (left, top and bottom) and the corresponding greyscale overview image (right), also shown in Figure 2. Magnified regions highlight examples of axonemal degradation. Scale bar: 200 nm.

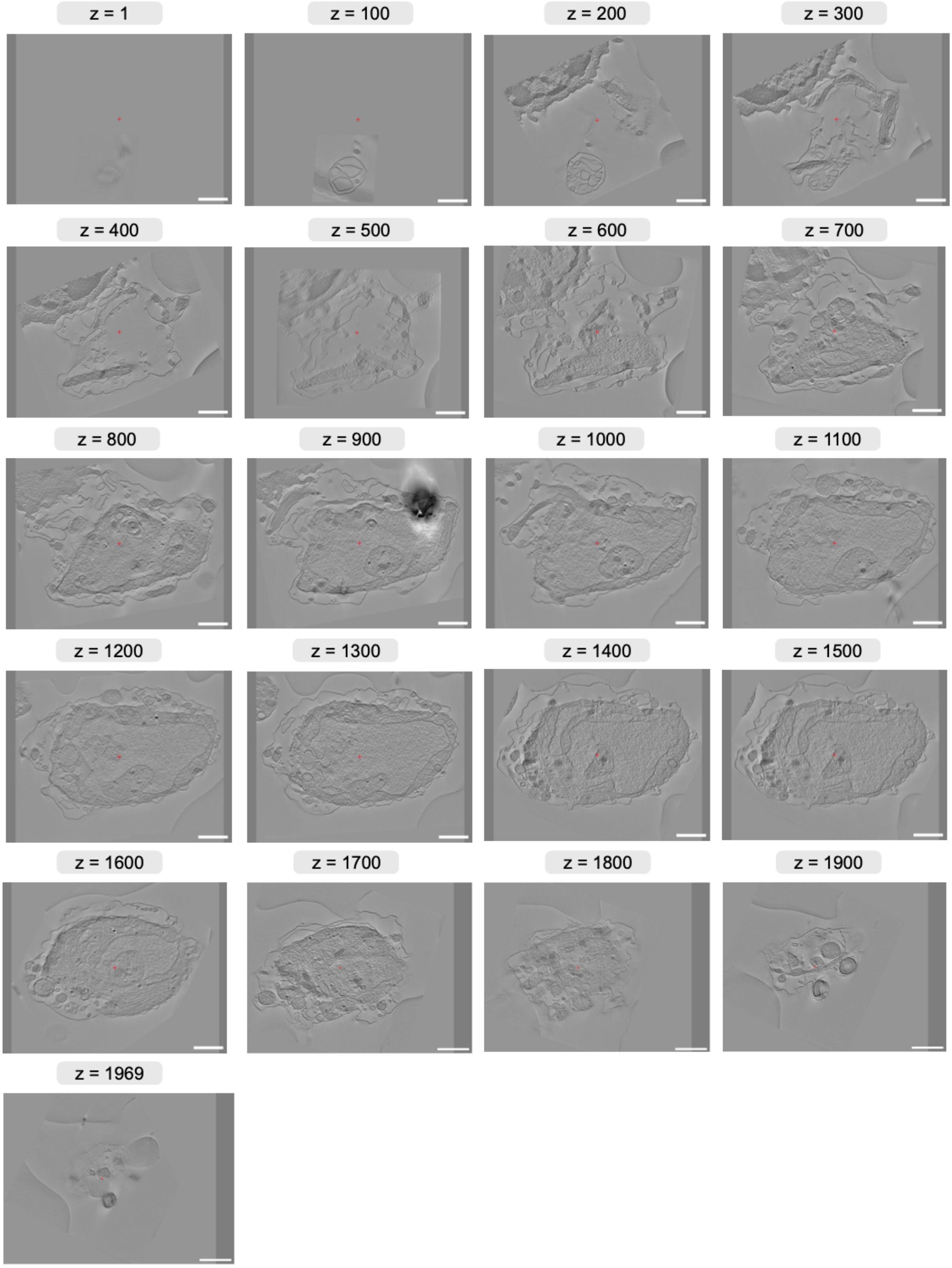


**Supplementary Figure 6: Overview of the whole volume ss-ET dataset of the wt gametocyte.**

Representative sections at intervals of 100 z-slices throughout the tomographic volume of the entire reconstructed exflagellating gametocyte. Whole volume wt gametocyte also shown in Figure 4. Scale bars: 1 µm.

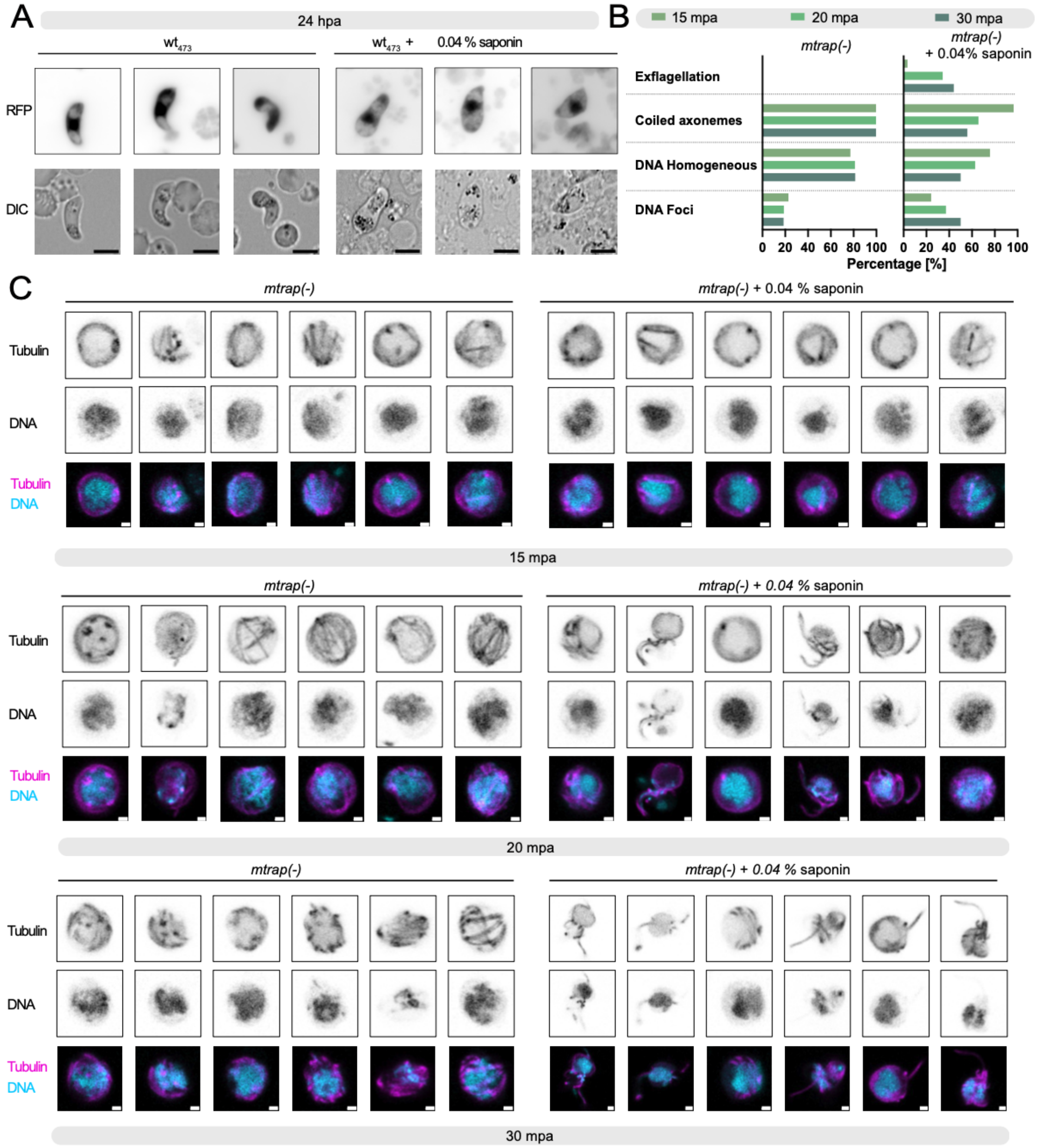


**Supplementary Figure 7: DNA distribution in *mtrap(-)* gametocytes with and without saponin treatment**

A. Representative images of WT ookinetes expressing RFP with and without saponin treatment. RFP and differential interference contrast (DIC) channels are shown separately. Single images acquired using widefield microscopy are shown. Scale bars: 1 µm.

B. Quantification of DNA distribution in *mtrap(-)* gametocytes with and without saponin treatment. A total of 94 gametocytes were analyzed across two independent biological replicates for untreated *mtrap(-)* and 70 gametocytes across two independent biological replicates for saponin-treated *mtrap(-)*.

C. Representative IFA images of *mtrap(-)* gametocytes with and without saponin treatment at 15, 20, and 30 minutes post-activation (mpa), as indicated. Images were acquired using Airyscan with a 63× oil-immersion objective. Tubulin and DNA signals are shown individually in greyscale, with merged images showing tubulin in magenta and DNA in cyan. Scale bars: 1 µm.

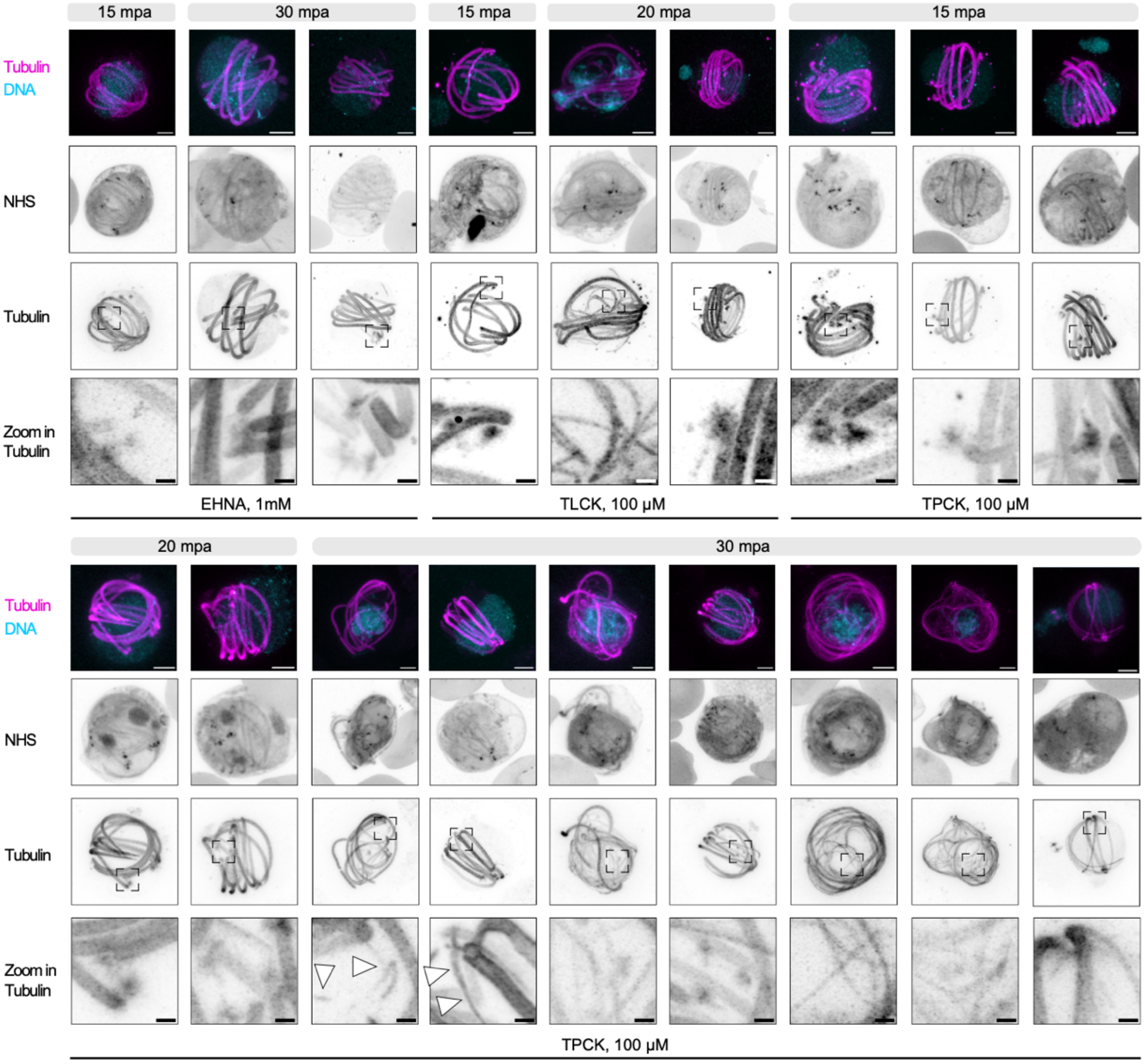


**Supplementary Figure 8: U-ExM reveals spindle microtubule organization in drug-treated WT gametocytes following inhibition of exflagellation.**

Representative U-ExM images of wt gametocytes treated with EHNA (1 mM), TLCK (100 µM), or TPCK (100 µM) at 15, 20, and 30 minutes post-activation (mpa), as indicated. Images were acquired using a 63× oil-immersion objective and are shown as maximum-intensity projections of z-stacks. NHS-ester, tubulin, and DNA (Hoechst) signals are displayed individually in greyscale, together with merged images showing tubulin in magenta and DNA in cyan. The bottom row shows zoom-ins of intranuclear MTOC and spindle MT regions. This panel shows the complete z-stack corresponding to the representative image previously shown in Figure 6F. Scale bar: 5 µm.

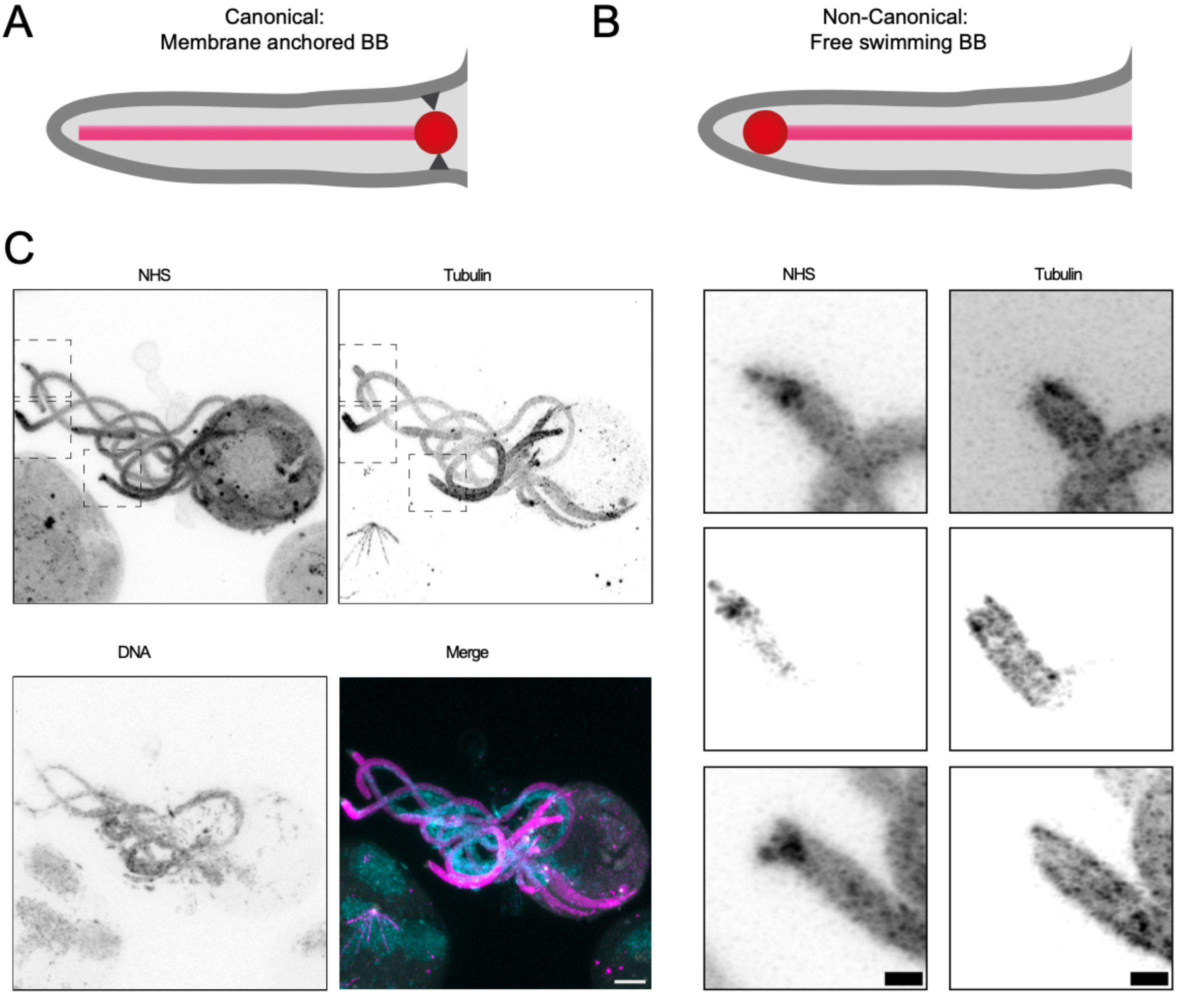


**Supplementary Figure 9: The non-canonical axoneme of *Plasmodium***

**A.** Schematic of a canonical membrane-anchored basal body (BB, red) and the corresponding axoneme (magenta).

**B.** Schematic of the non-canonical, non-membrane-anchored *Plasmodium* basal body (BB) and the corresponding axoneme (magenta).

**C.** Representative U-ExM images of a WT *P. berghei* gametocyte. Images were acquired using Airyscan with a 63× oil-immersion objective and are shown as maximum-intensity projections of z-stacks. NHS-ester, tubulin, and DNA (Hoechst) signals are displayed individually in greyscale, alongside a merged image showing NHS-ester (grey), tubulin (magenta), and DNA (Hoechst, cyan). Three magnified views show close-ups of the basal body (BB) region. Scale bar: 5 µm for the whole-cell image and 1 µm for the magnified views.

#### Supplementary Video Legends

**Supplementary Videos 1–4.** Serial-section electron tomography (ss-ET) of four different *mtrap(-)* gametocytes at different time points: (1) 20 mpa, (2) 20 mpa, (3) 30 mpa, and (4) 40 mpa. Each video shows the complete z-stack with the corresponding surface-rendering and a 3D model rotated 360° around both the x- and y-axes. Selected regions of these datasets are shown in Figure 2. Scale bar: 1 µm.

**Supplementary Video 5.** Serial-section electron tomography (ss-ET) of a wt gametocyte at 20 mpa undergoing exflagellation. The video shows two emerging microgametes during exflagellation. The corresponding WT data are shown in Figure 4. Scale bar: 1 µm. Frame rate: 75 fps.

**Colour code (Videos 1–5):** Parasite membrane, yellow; red blood cell membrane (RBCM)/parasitophorous vacuole membrane (PVM), orange; axonemes, magenta; nucleus, blue; intranuclear microtubules, violet; microtubule-organising centre (MTOC), red.
